# The MSON complex couples non-self RNA recognition to HUSH-mediated recruitment and heterochromatin formation

**DOI:** 10.64898/2026.12.08.772238

**Authors:** Redi Metali, João A. Paulo, Steven P. Gygi, Danesh Moazed

## Abstract

In mammalian cells, the HUSH complex preserves genome integrity by recognizing and silencing retrotransposon and intronless RNA transcription. How HUSH distinguishes target RNAs from self-transcripts that normally evade silencing remains unclear. Here, we identify MSON (Multivalent Sensor Of Non-self RNA), composed of SAFB RNA binding proteins and ZNF638, as an RNA recognition complex that recruits HUSH to non-self RNAs. MSON recognizes sequence-diverse RNA targets that share an RNA sequence-architecture composed of a continuous and dense organization of G/A-rich SAFB-associated motifs. We further show that ZNF638 contains seven highly conserved SAFB-interacting motifs and a distinct domain that binds to the TASOR subunit of HUSH, thus physically linking non-self RNA recognition to HUSH recruitment and heterochromatin formation. Rational rewriting of SAFB motif organization can render MSON/HUSH-sensitive transcripts resistant to silencing or confer susceptibility on otherwise resistant transcripts. Together, our findings reveal how recognition of non-self RNA sequence leads to selective HUSH-mediated silencing.

## INTRODUCTION

Cells have evolved sequence-based immune systems to counteract viral and transposon-derived nucleic acid activity. CRISPR-Cas systems in prokaryotes and RNAi-related pathways in eukaryotic cells rely on encoded repertoires of small RNA guides to identify and silence invasive DNA or RNA through sequence complementarity^1,2^. In mammalian somatic cells, the HUSH complex (composed of TASOR, PPHLN1 and MPP8) recognizes and silences, via SETDB1-dependent H3K9me3 deposition and MORC2-mediated chromatin compaction, transcription from retrotransposons, retroviruses and intronless elements^3–8^. Unlike guide RNA-based surveillance systems, HUSH must distinguish a broad range of sequence-diverse targets without relying on an encoded repertoire of complementary RNA guides or prior exposure to these sequences.

Transcription is the first step in the life cycle of replicating genetic elements and a critical point of control for limiting their propagation^9,10^. In human cells, transcripts produced from these transposable elements carry sequence features that direct HUSH recruitment to specific chromatin loci^11^. Consistent with selective targeting, HUSH preferentially associates with long (>1.5 kb), A-rich exonic transcripts, whereas introns (>1 kb) protect against silencing, indicating that exonic and intronic features exert opposing, length-dependent effects on susceptibility to silencing. However, how HUSH recognizes sequence-diverse RNAs or how intron-containing host transcripts evade this surveillance remain unresolved.

The HUSH subunit PPHLN1 has been proposed to bind such long intronless RNAs and contribute to the initiation of silencing^12,13^, yet PPHLN1 and the other core HUSH subunits lack recognizable sequence-specific RNA-binding domains, raising the possibility that selective silencing of HUSH-target RNAs may be mediated by additional factors. Several RNA-binding proteins (RBPs), including HNRNPL, nucleolin, MOV10 and PABPC1, have been reported to interact with LINE-1 RNA and regulate L1 expression^14–16^. More recently, the scaffold attachment factor B proteins (SAFB1, SAFB2, and SLTM) have been shown to preferentially bind long purine- and adenosine-rich stretches within sense-strand L1 RNA and restrict L1 activity^17,18^. SAFB proteins also associate with satellite RNAs and contribute to heterochromatin organization^19^. In these studies, however, SAFB proteins were proposed to act mainly at the post-transcriptional level, retaining L1 RNA in the nucleus and suppressing exonization and cryptic processing of intronic transposons^17,18^. Although similar sequence-specific RNA recognition events could potentially be coupled to selective HUSH recruitment and H3K9me3 deposition, the factors responsible for recognizing HUSH target RNAs, the sequence features they recognize, and how this recognition is coupled to heterochromatin formation have remained undefined.

Here, we identify the recognition machinery and the RNA sequence features that direct specific HUSH recruitment. We show that a previously unrecognized sequence-architecture of SAFB-associated motifs is required for HUSH susceptibility, and that this sequence information is recognized by the MSON complex, which couples SAFB RNA recognition to HUSH through ZNF638 interactions with both SAFBs and TASOR. We further identify a second, MSON-independent mode of HUSH targeting which relies on a distinct RNA sequence signature, suggesting that two parallel sequence-dependent recognition mechanisms direct specific HUSH recruitment. Together, these findings provide a mechanistic explanation for how HUSH is selectively recruited to diverse RNA targets and how host genes escape surveillance.

## RESULTS

### Intronless Cas9 and LINE-1 RNAs associate with SAFB proteins, ZNF638 and the HUSH complex

To identify factors that associate with HUSH-target RNAs in an unbiased manner, we generated HEK293T cells expressing piggyBac stably integrated intronless or intron-containing eGFP-Cas9 reporters and performed Chromatin Isolation through RNA Purification and mass spectrometry analysis (ChIRP-MS) against the eGFP-Cas9 RNA. Cas9 RNA was selected because it is absent in the human transcriptome, enabling specific capture of both reporter variants using the same probe sets and allowing direct comparison of intronless and intron-containing RNPs. As expected, the intronless reporter was silenced in a HUSH-dependent manner, whereas the intron-containing version was HUSH-resistant (Figure 1A). Initial ChIRP-MS of intronless eGFP-Cas9 RNA in wildtype cells yielded no detectable enrichment, while a parallel positive control ChIRP-MS for U1 RNA successfully identified U1-associated RNA binding proteins (RBPs; Figure 1B, Table S1). Because the intronless eGFP-Cas9 reporter is HUSH-silenced in wildtype cells, we reasoned that low RNA abundance may limit pulldown recovery. We therefore performed intronless eGFP-Cas9 ChIRP-MS in ΔTASOR cells and eGFP-Cas9 + intron ChIRP in wildtype cells and observed robust and specific RNA pulldown (Figure 1C). Peptide enrichment in ChIRP-MS experiments was normalized to GAPDH mRNA ChIRP (Set C) from matched lysates to control for pulldown specificity (Figure 1C). ChIRP-MS revealed that intronless eGFP-Cas9 RNA associated with SAFB proteins, ZNF638, RBM12B, and POLDIP3, whereas the intron-containing version did not (Figure 1D, Table S2). We note that POLDIP3 was also enriched in GAPDH pulldowns from the other two lysates (Table S2). To increase reporter expression without directly disrupting HUSH components, we knocked-out SETDB1 in wildtype cells expressing the eGFP-Cas9 reporter (creating a non-clonal knock-out population), sorted GFP⁺ cells, and repeated Cas9 ChIRP-MS (Figure S1A,B). The results showed that SAFBs and ZNF638 still associated with eGFP-Cas9, although more weakly than in ΔTASOR cells (Figure S1C, Table S3).

**Figure 1.**
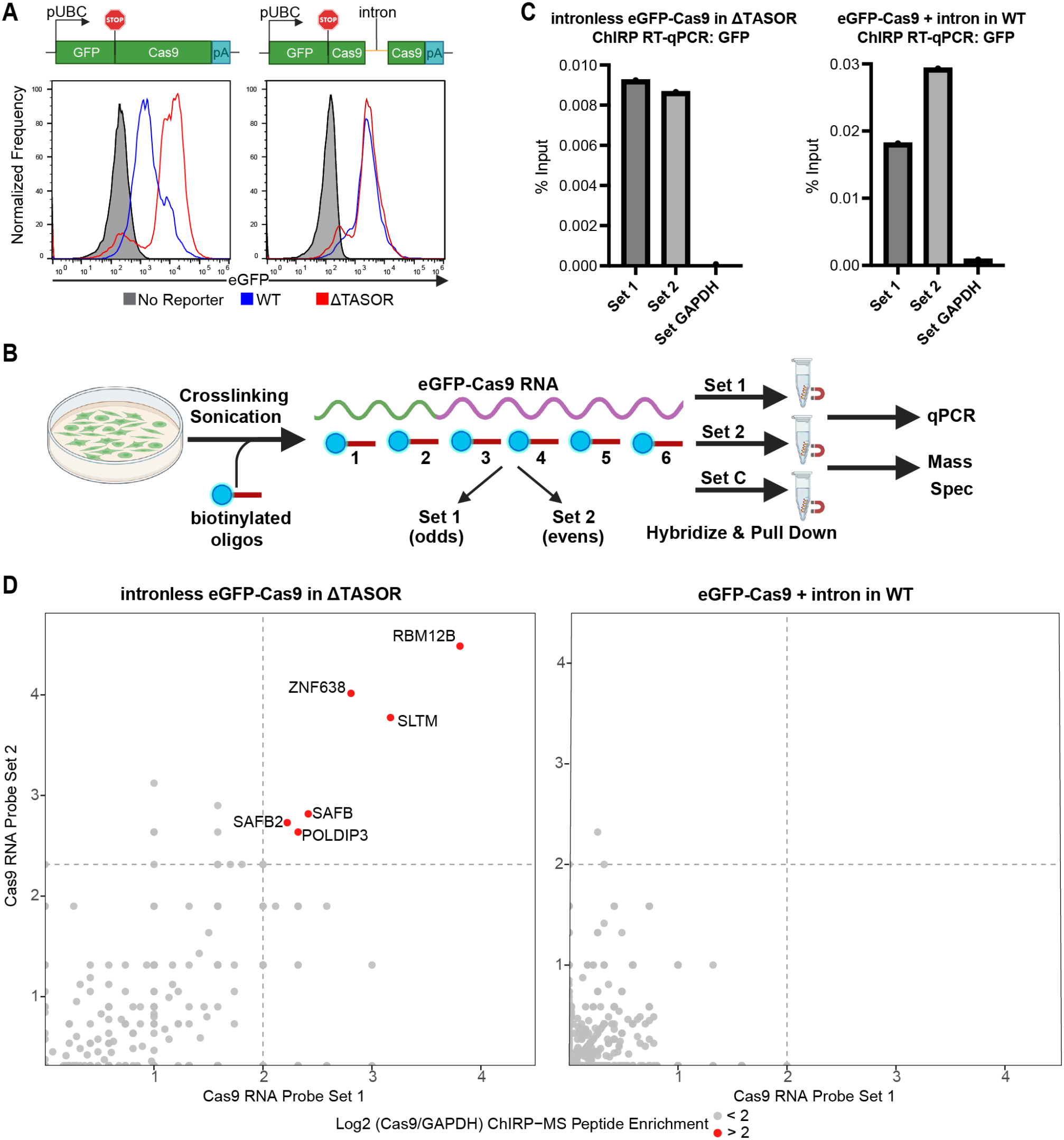
Intronless Cas9 RNA associates with SAFB proteins and ZNF638. **(A)** Schematics of intronless (left) and intron(EF1b)-containing (right) eGFP–Cas9 reporters and corresponding FACS histograms of GFP expression in wildtype and ΔTASOR cells following reporter integration and antibiotic selection. **(B)** Schematic of the ChIRP–MS workflow, including crosslinking, sonication, hybridization with antisense biotinylated DNA probes, recovery of target RNPs, and analysis by RT–qPCR and mass spectrometry. eGFP–Cas9 probes were divided into two independent sets comprising alternating odd- and even-numbered probes, and three pulldowns were performed from each lysate using probe set 1, probe set 2, or GAPDH mRNA control probe set C. **(C)** ChIRP RT–qPCR validation for pulldown recovery of intronless (left) and intron-containing (right) eGFP–Cas9 RNA. Each cell lysate was divided into three independent pulldowns using eGFP–Cas9 probe set 1, eGFP–Cas9 probe set 2, or GAPDH mRNA probe set C as a control. **(D)** ChIRP–MS analysis of proteins associated with intronless eGFP–Cas9 RNA in ΔTASOR cells and intron-containing eGFP–Cas9 RNA in wildtype cells using the two independent eGFP–Cas9 probe sets. Enrichment measured with probe set 1 is plotted on the x-axis and probe set 2 on the y-axis. Values are shown as log2 fold enrichment relative to peptide counts recovered by GAPDH mRNA ChIRP. Proteins successfully recovered with both probe sets are highlighted in red.

We next used ChIRP-MS to analyze endogenous LINE-1 ORF2 RNA. ORF2 probes were designed using a custom script that accounts for L1 sequence variation, maximizing coverage of young, full-length elements. Consistent with the GFP-Cas9 results, endogenous ORF2 ChIRP-MS performed in wildtype cells identified ZNF638, RBM12B, SAFBs, and HUSH subunits (TASOR and PPHLN1), as well as additional RBPs such as RBMXL1, NCOA5, CHTOP, and LUC7L3 (Figure S1D-F). We further repeated ChIRP-MS targeting an eGFP-ORF2 HUSH-target reporter in ΔTASOR cells. ORF2 ChIRP-MS in ΔTASOR cells identified the same set of proteins as in wildtype cells and additionally detected L1 ORF1p, TASOR2, CLK3, SPEN, and THRAP3. Notably, PPHLN1 remained strongly enriched in ΔTASOR cells, suggesting that PPHLN1 associated with ORF2 RNA independently of TASOR (Figure S1F, Table S4). Together, these experiments identify SAFB proteins and ZNF638 as candidate components of an RNA-recognition machinery associated with HUSH target RNA.

### ZNF638 and SAFBs are required for HUSH-dependent silencing

Both ZNF638 and SAFB proteins have previously been implicated in repression of LINE-1 or other HUSH-targeted sequences^17–21^. ZNF638 is required for HUSH-dependent silencing of unintegrated MLV DNA, whereas the closely related RNA-binding proteins SAFB1, SAFB2 and SLTM inhibit exonization and expression of intronic LINE-1. We therefore asked whether these factors function in HUSH-mediated silencing of our reporters.

To test the role of ZNF638, we generated clonal ΔZNF638 cells (Figure S2A) and introduced de novo integrations of HUSH-target reporters. FACS analysis showed that the intronless eGFP-Cas9 reporter failed to undergo silencing in ΔZNF638 cells and was expressed at levels comparable to ΔTASOR cells (Figure 2A, top middle panel). Consistent with this result, RT-qPCR showed increased RNA levels, while H3K9me3 failed to accumulate at the reporter locus (Figure 2B,C; middle panel). By contrast, expression and H3K9me3 levels of eGFP alone or the intron-containing eGFP-Cas9 reporter were unaffected by ZNF638 loss (Figure 2A, Figure S2B), indicating that introns protect against ZNF638-dependent silencing, as they do against HUSH-mediated repression.

**Figure 2.**
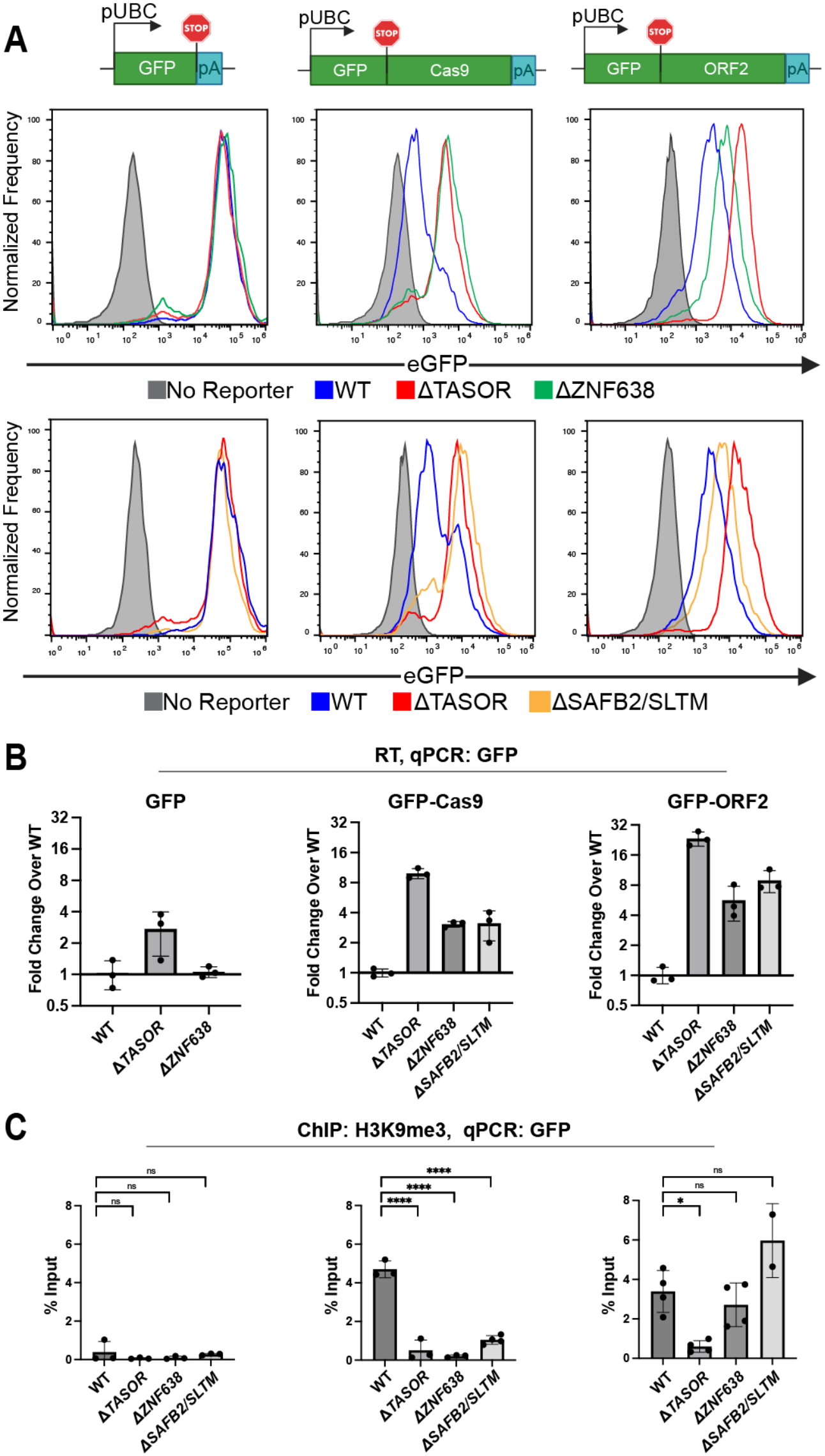
ZNF638 and SAFB proteins are required for HUSH-dependent silencing of intronless RNA. **(A)** Schematics of the eGFP, eGFP–Cas9, and eGFP–ORF2 reporter constructs, with corresponding GFP expression FACS histograms in wildtype, ΔTASOR, ΔZNF638, and ΔSAFB2/ΔSLTM cells. **(B)** RT–qPCR analysis of reporter RNA levels in wildtype and mutant cells, normalized to GAPDH mRNA and plotted as log2 fold change relative to wildtype. The same PCR primer pair targeting eGFP sequence was used for all three reporters. Each dot represents an independent biological replicate derived from an independent de novo reporter integration and selection. Data are presented as mean ± SD. **(C)** ChIP–qPCR analysis of H3K9me3 enrichment at the corresponding reporter loci, plotted as percent input. The same primer pair targeting eGFP was used for all three reporters. Each dot represents an independent biological replicate derived from an independent de novo reporter integration and selection. Statistical significance between genotypes was assessed by ordinary one-way ANOVA. Data are presented as mean ± SD.

ZNF638 has previously been proposed to recognize C-rich DNA motifs during HUSH-dependent silencing of unintegrated MLV DNA^20^. Although Cas9 lacks C-rich motifs, we tested the function of the putative ZNF638 DNA-binding domain (DBD) and MH3-Zinc finger containing domain, both of which have been proposed to be required for MLV silencing. Both ΔDBD and ΔMH3 ZNF638 rescue vectors restored HUSH silencing in ΔZNF638 cells (Figure S2C), suggesting that ZNF638 targeting of Cas9 occurs through a mechanism distinct from its recognition of MLV. Canonical HUSH-mediated silencing requires RNA transcription and interactions with the transcription termination machinery^8,22^. We therefore asked whether ZNF638-dependent Cas9 repression is similarly specified by the transcribed RNA. A reverse-complement Cas9 reporter (eGFP-Cas9^rev^) was resistant to both TASOR- and ZNF638-dependent silencing, indicating that susceptibility to silencing is determined by the sequence of the transcribed RNA (Figure S2B, right panel).

We next examined whether SAFB proteins contribute to HUSH-mediated repression. SAFB1, SAFB2 and SLTM are closely related paralogs, and their simultaneous depletion has previously been required to reveal their role in LINE-1 repression^18^. Following this approach, we initially depleted all three proteins using siRNAs in wildtype cells expressing eGFP-Cas9. Triple depletion produced modest desilencing of the intronless eGFP-Cas9 reporter (Figure S2D). To determine whether SAFB proteins are required to establish HUSH-silencing at de novo integrations, we generated clonal ΔSAFB2 cells and subsequently derived ΔSAFB2/ΔSLTM double-knockout (DKO) cells. We were unable to recover ΔSAFB1 clones in HEK293T cells, consistent with reports that SAFB1 is essential in multiple cell types (DepMap). Whereas ΔSAFB2 cells showed no detectable defect in reporter silencing (Figure S2E), ΔSAFB2/ΔSLTM cells failed to silence newly integrated intronless eGFP-Cas9, phenocopying ΔZNF638 and ΔTASOR cells (Figure 2A, middle panel; Figure S2F). Reporter RNA levels were increased accordingly, while H3K9me3 failed to accumulate at the reporter locus, closely recapitulating the ΔZNF638 phenotype (Figure 2B,C; middle panel). Thus, ΔSAFB2/ΔSLTM and ΔZNF638 cells exhibit closely matched transcriptional and chromatin phenotypes, supporting a functional relationship between SAFB proteins and ZNF638 in HUSH-mediated silencing.

Having established closely matched requirements for ZNF638 and SAFB proteins in Cas9 HUSH-dependent silencing, we next asked whether this relationship extends to HUSH-mediated silencing of LINE-1/ORF2. In contrast to Cas9, HUSH-silencing of eGFP-ORF2 reporter showed only partial dependence on ZNF638 or SAFBs. In ΔZNF638 and ΔSAFB2/ΔSLTM cells, eGFP-ORF2 was expressed at intermediate levels between wildtype and ΔTASOR cells by both FACS and RT-qPCR analysis (Figure 2A-C; right panels). Despite this transcriptional phenotype, H3K9me3 at the ORF2 reporter remained largely unchanged in both mutants, whereas it was strongly reduced in ΔTASOR cells (Figure 2C, right panel). Thus, ZNF638 and SAFB loss produced closely matched phenotypes at both Cas9 and ORF2, but they were only partially required for ORF2 silencing. To investigate the basis of this partial dependence, we performed ChIRP-MS targeting eGFP-ORF2 RNA in ΔZNF638 cells. SAFB proteins and HUSH subunits remained robustly associated with ORF2 RNA in the absence of ZNF638 (Figure S2G, Table S5), indicating that ORF2 can retain these interactions despite loss of ZNF638. Finally, to determine whether differences in ZNF638 dependence extend more broadly across HUSH targets, we tested six additional exons spanning approximately 1–5 kb and diverse sequence compositions. Reporters that required TASOR for HUSH-silencing showed the same degree of dependence on ZNF638 (Figure S2H). The only exception was an eGFP:TASOR (5 kb) reporter, where HUSH-dependent silencing and H3K9me3 were only partially dependent on ZNF638, similar to the eGFP:ORF2 reporter. Together, these findings demonstrate that loss of SAFB proteins or ZNF638 produces closely matched silencing defects across diverse HUSH targets, supporting their function in a shared functional pathway. Their partial requirement at certain targets further suggests the existence of a second, SAFB/ZNF638-independent pathway required for HUSH-silencing.

### A SAFB-associated RNA sequence architecture is required for HUSH target recognition

Since SAFB proteins and ZNF638 function together in HUSH-mediated silencing (Figure 1 and 2), we next asked how HUSH-target RNAs are distinguished from non-target RNAs. Because ZNF638 and SAFB proteins associate with HUSH-target RNAs independently of TASOR, and SAFB proteins remain associated with these RNAs in the absence of ZNF638 (Figure 1D; Figure S2H), we hypothesized that SAFB proteins may act upstream of HUSH by directly recognizing sequence features within target RNAs. Previous studies have shown that SAFB proteins preferentially associate with long, purine-rich exons and intronic LINE-1 sequences, suggesting that their RNA-binding preferences could provide such a recognition mechanism^17–19, 21^. Indeed, human SAFB1 CLIP experiments identified enrichment of eight purine-rich pentamers (GAAGA, AAGAA, AGAAG, AGAAA, GAAAA, AAGAG, AGGAA and AAAGA), together with the related GAA, AGA and AAG trimers^23^. We therefore examined the distribution of these SAFB-associated motifs across HUSH-sensitive and HUSH-resistant RNAs. HUSH-target reporters containing Cas9, ORF2, or ZNF638 cDNA exhibited high densities of SAFB motifs distributed continuously across their coding sequences, whereas HUSH-resistant RNAs, including intron-containing Cas9 reporters, eGFP-Cas9^rev^ and PELP1 cDNA, were either motif-depleted or showed discontinuous motif organization (Figure 3A,B; Figure S3A-H). Thus, susceptibility of long exonic sequences to HUSH-mediated silencing correlates with the presence of continuous SAFB motifs.

**Figure 3.**
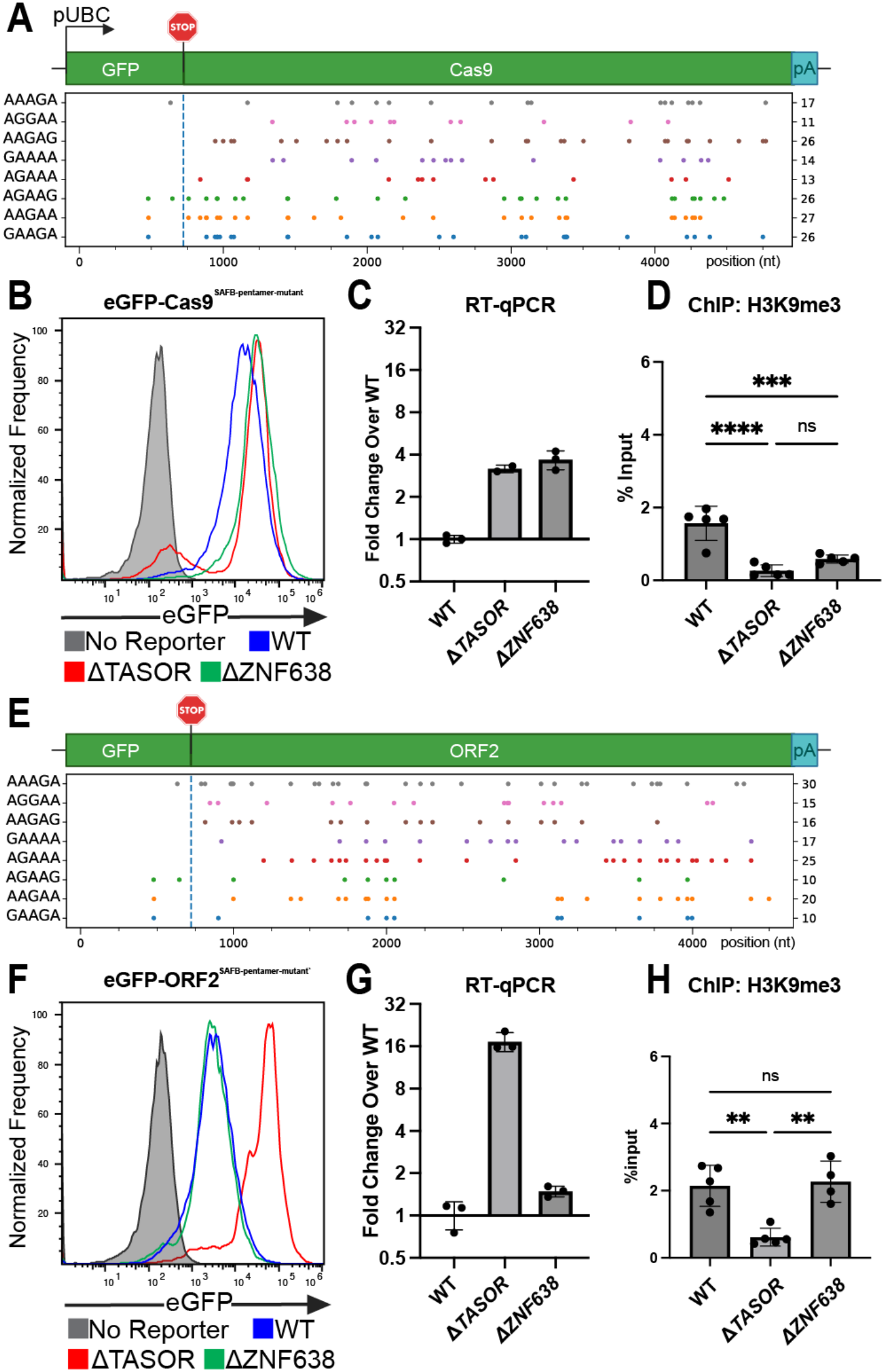
SAFB motifs specify the ZNF638-dependent mode of HUSH targeting. **(A)** Distribution of SAFB-associated pentamer motifs across the eGFP–Cas9 reporter sequence. The dashed line indicates the position of the eGFP stop codon. **(B)** FACS analysis of the SAFB-pentamer-mutant eGFP–Cas9 reporter in wildtype, ΔTASOR and ΔZNF638 cells. **(C)** RT–qPCR analysis of SAFB pentamer-mutant eGFP–Cas9 reporter RNA levels, normalized to GAPDH mRNA and plotted as log2 fold change relative to wildtype. **(D)** ChIP–qPCR analysis of H3K9me3 enrichment at the SAFB pentamer-mutant eGFP–Cas9 reporter locus, plotted as percent input. **(E)** Distribution of SAFB-associated motifs across the eGFP–ORF2 reporter sequence. The dashed line indicates the eGFP stop codon. **(F)** FACS analysis of the SAFB pentamer-mutant eGFP–ORF2 reporter in wildtype, ΔTASOR, and ΔZNF638 cells. **(G)** RT–qPCR analysis of SAFB pentamer-mutant eGFP–ORF2 reporter RNA levels, normalized to GAPDH mRNA and plotted as log2 fold change relative to wildtype. **(H)** ChIP–qPCR analysis of H3K9me3 enrichment at the SAFB pentamer-mutant eGFP–ORF2 reporter locus, plotted as percent input. For **(C), (D), (G), and (H)**, each dot represents an independent biological replicate derived from an independent population following de novo piggyBac reporter integration and selection. Statistical significance between genotypes in **(D)** and **(H)** was assessed by ordinary one-way ANOVA. Data are presented as mean ± SD.

To test whether SAFB-associated motifs are required for HUSH-mediated silencing, we generated a modified Cas9 reporter in which G residues within the eight defined SAFB pentamer motifs were substituted with C, a mutagenesis strategy previously shown to disrupt SAFB-dependent regulation of alternative exon inclusion^23^. The resulting eGFP-Cas9^G→C^ reporter escaped HUSH-dependent repression and showed strongly reduced H3K9me3 accumulation (Figure 3B-D), indicating that the motifs were required for HUSH-mediated silencing. However, the eGFP-Cas9^G→C^ reporter was not completely derepressed and some residual HUSH-dependent H3K9me3 remained at the reporter locus (Figure 3D). We reasoned that this residual silencing might be supported by additional SAFB motifs that may include the GAA, AGA and AAG trimers remaining outside the mutated pentamers. We therefore generated an eGFP-Cas9^trimer^ reporter in which all occurrences of these trimers were disrupted by G-to-C substitutions. Unlike the pentamer mutant, the trimer mutant failed to accumulate any TASOR- or ZNF638-dependent H3K9me3 (Figure S3J,K), indicating that motifs including the remaining core trimers account for the residual HUSH-dependent H3K9me3 in the pentamer mutant.

We next tested whether SAFB motifs similarly contribute to HUSH-repression of the LINE-1 ORF2 reporter by disrupting the defined SAFB pentamer motifs. Consistent with the partial requirement for ZNF638 and SAFB proteins (Figure 2A–D), the resulting eGFP-ORF2^G→C^ reporter remained silenced and heterochromatinized in a HUSH-dependent manner (Figure 3E-H). Strikingly, however, reporter expression, RNA levels and H3K9me3 in ΔZNF638 were indistinguishable from those in wildtype cells (Figure 3F-H). Thus, whereas disruption of SAFB motifs in Cas9 impaired HUSH-dependent silencing and H3K9me3 deposition, disruption of the same motifs in ORF2 eliminated the ZNF638-dependent component of silencing while leaving HUSH-dependent silencing intact. Thus, disruption of SAFB-associated motifs in ORF2 selectively abolished the ZNF638-dependent component of silencing while preserving HUSH-dependent repression and H3K9me3 deposition. These findings reveal that, in addition to its SAFB-associated motif architecture, ORF2 contains additional RNA sequence features capable of directing HUSH silencing independently of the SAFB/ZNF638 pathway.

We therefore asked whether altering ORF2 sequence composition would change the dependence on these two HUSH-targeting pathways. To address this, we examined ORFeus2, an extensively codon-optimized ORF2 sequence with reduced A-richness and approximately 25% nucleotide divergence, previously shown to be HUSH-silenced^11,24^. Despite the sequence remodeling, ORFeus2 retains the SAFB motifs distributed throughout its coding sequence, albeit at lower density than native ORF2 (Figure S3I). Strikingly, unlike wildtype ORF2, ORFeus2 HUSH silencing and H3K9me3 deposition were entirely dependent on ZNF638 (Figure S3L-N) and SAFB pentamer motifs (Figure S3O). Thus, sequence remodeling shifted ORF2 silencing to complete ZNF638 dependence, suggesting that additional sequence features that may include A-richness but not SAFB motifs, contribute to the ZNF638-independent pathway. Together, these findings indicate that silencing of HUSH-target RNAs, depending on their sequence composition, can be specified through the SAFB/ZNF638-dependent pathway, the alternative pathway, or a combination of both.

### SAFB motif architecture and sequence context determine HUSH susceptibility

We next asked how introns protect transcripts from HUSH silencing^8,11^. Although intron-containing reporters retain numerous SAFB motifs, they neither strongly associate with SAFB proteins (Figure 1D) nor undergo HUSH-mediated repression (Figure 1A; Figure S2B). Together with the discontinuous SAFB motif organization observed in HUSH-resistant RNAs (Figure S3A,E,I), these findings suggested that motif abundance alone is insufficient and that the continuity or the broader organization of the SAFB motif signature may also be important for target recognition. We therefore tested whether disrupting motif continuity is sufficient to protect an otherwise HUSH-sensitive RNA.

To test whether disruption of SAFB motif continuity influences HUSH recognition, we inserted 2-kb coding sequences with different SAFB motif content into the eGFP-Cas9 reporter (Figure S4A). Motif-rich sequences derived from ORF2 or ZNF638 cDNA enhanced HUSH-dependent repression, whereas insertion of a 2-kb motif-poor PELP1 sequence reduced repression to levels comparable to those observed following intron insertion (Figure S4B, 3I). However, insertion of a 1-kb reverse-complemented sequence of the protective intron, which contained more SAFB motifs than PELP1, had little effect on HUSH-mediated repression (Figure S4B). Thus, interruption of SAFB-motif continuity can reduce HUSH susceptibility, whereas extension with motif-rich sequences can have the opposite effect.

To determine whether SAFB motifs can predict HUSH susceptibility, we searched the human transcriptome for long (>3.5 kb) mRNAs depleted of SAFB motifs. Five of the most motif-depleted candidates (MBD6, OPLAH, WDR90, CRB2 and MST1R) were cloned into the eGFP reporter, and all were resistant to HUSH-mediated repression (Figure S5A-C). Thus, despite their length, exonic transcripts with weak SAFB motif signatures are not HUSH substrates, supporting SAFB motif content as a necessary determinant of HUSH susceptibility.

We next asked whether the converse is true: can increasing SAFB motif density convert a HUSH-resistant RNA into a HUSH target? We maximized SAFB motif density within the HUSH-resistant PELP1 coding sequence while preserving its amino acid sequence (Figure S5A). Despite a substantial increase in motif content, eGFP-PELP1^MAX^ remained resistant to HUSH-mediated repression (Figure S5C), indicating that increased motif density alone is not sufficient for silencing. However, whereas eGFP-2×PELP1 remained resistant, eGFP-2×PELP1^MAX^ exhibited modest HUSH-dependent repression (Figure S5C). We observed similar sequence-dependent effects with additional resistant transcripts: SAFB motif maximization of WDR90 failed to confer HUSH susceptibility, whereas maximization of OPLAH, which achieved the highest local SAFB motif density, rendered the reporter strongly HUSH-sensitive (Figure S5B-C). Together, these experiments define a combinatorial sequence logic for SAFB/ZNF638-dependent HUSH targeting. Long RNA length provides a permissive substrate, while a sufficiently dense and continuous SAFB motif architecture promotes recognition. However, motif abundance and continuity alone are not sufficient for HUSH silencing, suggesting that the effectiveness of the SAFB signature may also depend on additional rules governing motif grammar and/or the surrounding RNA sequence context. These additional RNA features are likely combinatorial and cannot be reduced to simple sequence rules yet.

Finally, we asked whether the RNA sequence principles underlying HUSH recognition could be exploited to rationally engineer transgenes with reduced susceptibility to epigenetic silencing. We developed a preliminary AI-guided-platform that rewrites synonymous coding sequence by disrupting SAFB-motif-signature and their continuous motif architecture while preserving the encoded protein (Figure S6A). Applying this framework to a Cas9-GFP transgene substantially reduced HUSH-dependent repression and increased transgene expression (Figure S6B-E). Although this first design did not completely eliminate HUSH susceptibility due to amino acid sequence preservation constraints, these results establish proof of principle that expression and silencing susceptibility can be engineered directly through synonymous coding-sequence design. Further optimization will therefore provide a strategy for improving the stability and expression of transgenes used in therapeutic and biotechnological applications.

### ZNF638 assembles with SAFB proteins in the MSON complex and associates with HUSH through a distinct TASOR-binding domain

Although SAFB proteins and ZNF638 associate with HUSH-target RNAs and show closely matched genetic requirements for repression, the biochemical basis of their functional relationships remained unclear. To determine whether these factors physically associate, we generated functional ZNF638–3×FLAG and TASOR–3×FLAG rescue cell lines in their respective knockout backgrounds (Figure S7A) and performed affinity purification followed by mass spectrometry (IP-MS). Our ZNF638 IP-MS recovered all three SAFB family proteins together with the HUSH components TASOR and PPHLN1 and additional RNA-associated proteins (Figure S7B, Table S7). While ZNF638 was previously identified among SAFB1 interactors^18^, whether these proteins interact directly and in a functionally important manner was unknown. Our biochemical and structural prediction experiments show that multiple ZNF638 acidic repeat modules associate with SAFB proteins into the MSON complex, coupling SAFB-bound RNA to HUSH recruitment and H3K9me3 deposition (see below).

Reciprocal TASOR IP-MS identified ZNF638 as a prominent interactor, whereas SAFB proteins were enriched at substantially lower levels (Figure S7C, Table S8). To determine whether ZNF638 was required for HUSH complex integrity, we repeated TASOR IP-MS in ΔZNF638 cells. In the absence of ZNF638, TASOR retained its interactions with MPP8 and PPHLN1, indicating that ZNF638 was not required for assembly of the core HUSH complex (Figure S7D, Table S7). Of the three SAFB proteins, SLTM, which was only slightly enriched in the TASOR immunoprecipitants, remained detectable in the immunoprecipitants from both wildtype and ΔZNF638 cells, suggesting that weak interactions between SLTM and HUSH were not entirely ZNF638-dependent. Together, these findings suggest that ZNF638 associates with both SAFB proteins and HUSH.

We next used AlphaFold3 (AF3) to predict possible direct interactions between ZNF638, SAFBs, and HUSH subunits. AF3 predicted a high-confidence interaction between the ZNF638 MH1 domain and a previously uncharacterized region of TASOR (residues 671–729), in which MH1 forms a three-helical pocket that accommodates an extended TASOR α-helix (Figure 4A,B). AF3 independently predicted interactions between the RRMs of SAFB and an acidic region of ZNF638 (residues 1536–1550) (Figure 4A,B). The SAFB RRM adopts the canonical RRM fold, comprising a four-stranded antiparallel β-sheet (β1–β4) packed against two α-helices in a β1–α1–β2–β3–α2–β4 topology, with the conserved RNA-binding surface located primarily on the β1 and β3 strands^25^. Notably, ZNF638 was predicted to engage the β2 region of the RRM, adjacent to but distinct from the canonical sequence-specific RNA-binding residues on β1 and β3 (Figure 4C).

**Figure 4.**
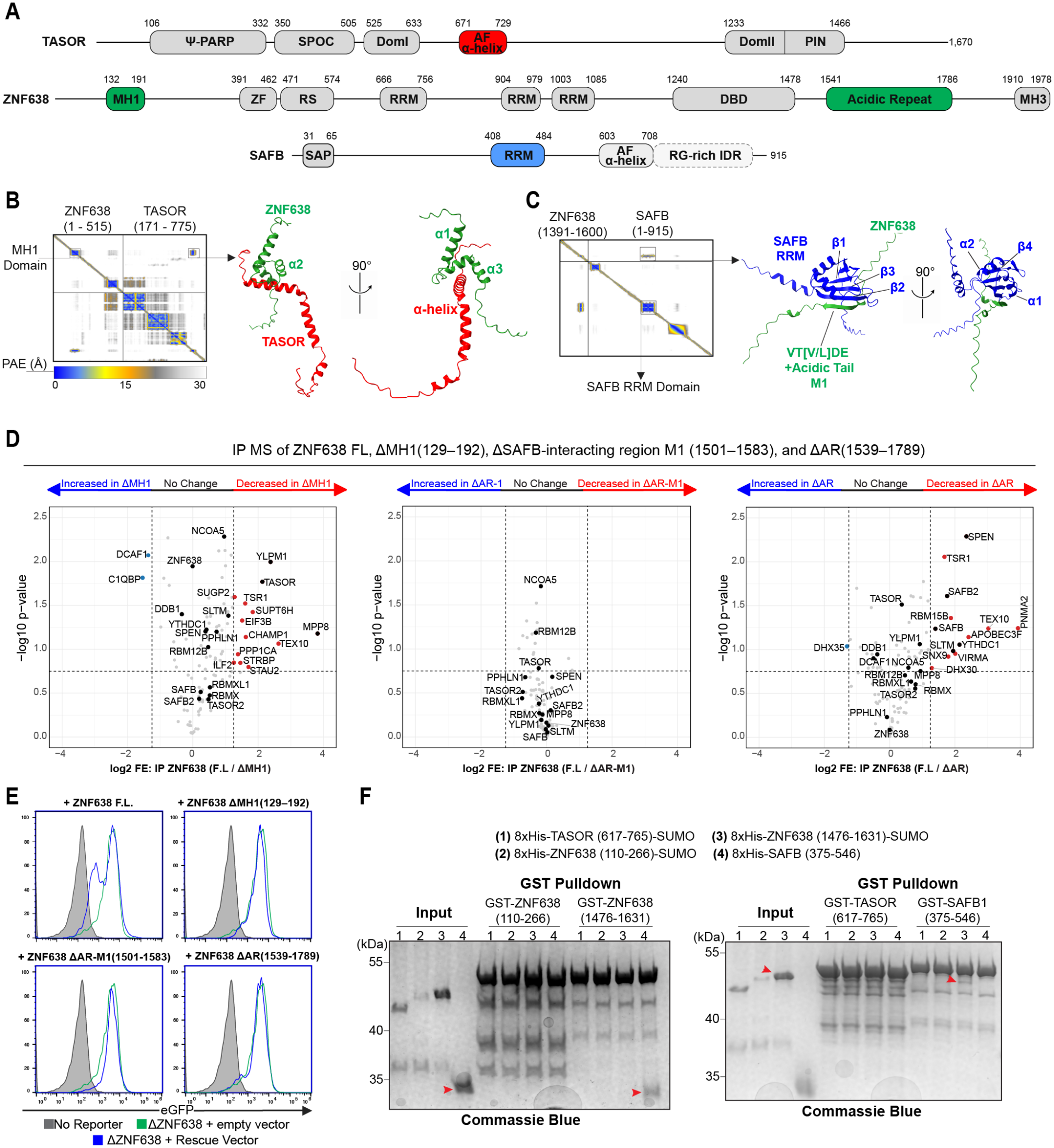
ZNF638 interacts with HUSH and SAFB proteins through distinct interaction modules. **(A)** Domain organization of TASOR, ZNF638, and SAFB1. The interaction regions examined in this study are highlighted in red, green, and blue, respectively. TASOR contains a catalytically inactive poly(ADP-ribose) polymerase-like domain (Ψ-PARP, also known as DUF3715), a Spen paralog and ortholog C-terminal (SPOC) domain, domains I and II (DomI and DomII), and a PilT N-terminal-like (PIN) domain. ZNF638 contains three matrin-3 homology regions (MH1, MH2, and MH3), with MH2 (not labeled) encompassing the three RNA recognition motifs (RRMs). ZNF638 also contains a zinc-finger-like domain (ZF), an arginine/serine-rich region (RS), a putative DNA-binding domain (DBD), and an acidic repeat region. SAFB1 contains a SAP domain (named for SAF-A/B, Acinus, and PIAS), an RRM (RNA Recognition Motif), and an arginine/glycine-rich intrinsically disordered region (RG-rich IDR). AF α-helix denotes an AlphaFold-predicted α-helical region. **(B, C)** AlphaFold3-predicted interaction interfaces between ZNF638 (residues 1–515) and TASOR (residues 171–775)(B), and between ZNF638 (residues 1391–1600) and full-length SAFB1 (residues 1–915)(C). The first SAFB-binding motif (M1) within the ZNF638 acidic repeat region is highlighted. Predicted aligned error (PAE) plots and structural models are shown for each interaction, including orthogonal 90° rotations to illustrate the binding interfaces. The PAE color scale indicates predicted positional error in ångströms (Å), with lower values reflecting greater confidence in relative positioning. **(D)** ZNF638 IP–MS comparing protein-protein interaction profiles of full-length ZNF638 with ΔMH1 (129–192), ΔSAFB-interacting region AR-M1(1501–1583), and full acidic repeat deletion ΔAR (1539–1789) deletion mutants. Peptide counts were first normalized to the untagged control and then to ZNF638 abundance within each IP. Data are then plotted as log2 fold change between full-length and mutant ZNF638 IPs, with proteins reduced in each mutant plotted to the right and proteins increased to the left. The y-axis represents −log10(P value). Two independent biological replicates were analyzed for each construct. **(E)** FACS analysis of eGFP–Cas9 reporter expression in ΔZNF638 cells rescued with full-length ZNF638 or the indicated domain-deletion mutants. **(F)** In vitro binding analysis of *E. coli*-purified ZNF638, SAFB, and TASOR fragments. The four His-tagged prey proteins, TASOR (617–765)-SUMO, ZNF638 (110–266)-SUMO, ZNF638 (1476–1641)-SUMO, and SAFB (375–546), are loaded from left to right. The same fragments were also purified as GST fusions. Following incubation of the GST fusion proteins with the four prey proteins and subsequent washes, the corresponding GST pulldowns are shown in the same left-to-right order as the prey inputs. Coomassie staining was used to visualize proteins. Red arrows highlight SAFB(375-546) and ZNF638(1476-1641)-SUMO.

To test whether the AF3-predicted interaction domains are required for their respective protein–protein interactions in cells, we expressed ZNF638 domain-deletion mutants in ΔZNF638 cells and repeated ZNF638 IP-MS. As predicted, ZNF638(ΔMH1) lost association with TASOR and MPP8 while preserving SAFB binding, confirming that MH1 is required for ZNF638 association with HUSH (Figure 4D, left).

Surprisingly, ZNF638(Δ1501–1583), lacking the initially AF3-predicted SAFB-binding region, retained SAFB association and showed an interaction profile largely indistinguishable from wildtype ZNF638 (Figure 4D, middle; Table S8). Re-examination of the ZNF638 acidic region using AF3 and sequence analysis identified seven related candidate SAFB-interacting motifs (SIM1-SIM7) distributed across the region. Sequence comparison revealed a shared architecture comprising a conserved [F/L]-VT[V/L]DE core predicted to directly contact the SAFB RRM, followed by a variable but consistently acidic D/E-rich C-terminal tail. The seven motifs were separated by disordered, charged linkers (Figure 4A-C; Figure S7E). Remarkably, this architecture was conserved across vertebrate evolution at multiple levels, including the SAFB-interacting core, the local core–tail organization, and the higher-order arrangement of seven motifs across the acidic region (Figure S7E), suggesting selective pressure to preserve not only individual SAFB-binding motifs but also the number of motifs and their repeated organization. AlphaFold3 predictions revealed similar binding modes between the ZNF638 AR-M1 motif and the RRMs of SAFB2 and SLTM, as well as between the other repeat motifs (AR-M7 is shown as an example) and the SAFB1 RRM, suggesting that multiple motifs within the acidic repeat region can engage SAFB-family proteins through the same conserved interaction module (Figure S8A-C). To test whether the entire acidic region (AR) was required for SAFB association, we generated ZNF638-ΔAR(1539–1789), which removes the acidic repeat region encompassing all seven predicted motifs. Deletion of the AR abolished ZNF638 association with SAFB proteins by IP-MS while preserving its association with HUSH, suggesting that the acidic repeat region is a distinct multivalent SAFB-binding module (Figure 4D, Table S8).

We next tested the ZNF638 deletion constructs used for IP-MS for their ability to rescue silencing in ΔZNF638 cells. ZNF638-ΔMH1 (129–192), ZNF638-AR-ΔM1 (1501–1583), and ZNF638-ΔAR (1539–1789) all failed to restore HUSH-mediated silencing in ΔZNF638 cells (Figure 4E), supporting the functional importance of these interaction regions.

We additionally tested the predicted interactions in vitro using purified protein fragments. A bacterially expressed GST-tagged ZNF638 AR subfragment (1476–1641) stably and specifically associated with the SAFB RRM (375–546) (Figure 4F, left panel), whereas GST-tagged ZNF638 MH1 (110–266) failed to detectably associate with the tested TASOR fragment (617–765), suggesting that the MH1 domain, although required, was not sufficient for ZNF638-TASOR association (Figure 4F, right panel). Together with the in vivo interaction data, these results show that the SAFB proteins and ZNF638 can form a complex, which we named the MSON (Multivalent Sensor Of Non-self RNA) complex.

### ZNF638 is required for HUSH-dependent silencing at endogenous loci

We next asked whether the genetic dependencies observed in our reporter assays extended to endogenous HUSH targets. We performed RNA-seq in wildtype, ΔTASOR and ΔZNF638 cells and analyzed transposable-element expression using TEtranscripts. In ΔTASOR cells, the youngest L1 families (L1HS, L1PA2) and the ALR, BSR and GSATII satellites showed the strongest upregulation (Figure S9A, left panel). These repeat classes were also among the most strongly upregulated in ΔZNF638 cells, but their upregulation was weaker than in ΔTASOR cells (Figure S9A, right panel). This is reminiscent of the partial dependence of our ORF2 reporter silencing on ZNF638.

At the gene level, differential expression analysis identified hundreds of up- and downregulated genes in each mutant. Initial inspection revealed two clear patterns: nearly all members of the clustered protocadherin gene family were upregulated in ΔTASOR, but unchanged in ΔZNF638 (Figure S9B). Similarly, replication-dependent histone genes were broadly downregulated in ΔTASOR but showed little change in ΔZNF638, consistent with a replication stress phenotype associated with TASOR loss^26^. Prompted by these coordinated changes, we performed HGNC gene-family enrichment analysis and found significantly altered families that were concordantly up- or downregulated in both knockout cells (Figure S9C). The KRAB-domain-containing genes, for example, an established HUSH target class characterized by a long terminal exon, were strongly upregulated in both mutants. Together, these analyses indicate that with a few exceptions, ΔZNF638 cells broadly recapitulate the transcriptional phenotype of ΔTASOR cells.

### ZNF638 is required for SAFB-associated suppression of intronic L1 and long-exon splicing

SAFB proteins have previously been shown to bind to and suppress exonization of genic L1s and long exons, while ZNF638 has also been implicated in regulating alternative splicing^18,27^. Given the assembly of ZNF638 and SAFB proteins into MSON and their shared genetic requirements for HUSH-dependent silencing, we asked whether ZNF638 may similarly be required for suppression of L1/long-exon inclusion. Two representative SAFB-bound regions, a long exon within VCAN and an intronic L1 within ODF2L, showed strong inclusion in ΔZNF638 but not wildtype or ΔTASOR cells (Figure S10A). Genome-wide analysis identified 72 high-confidence ZNF638-dependent exon-inclusion events, of which 31 (43%) overlapped SAFB-binding peaks and most were unaffected by TASOR loss (Figure S10B; Table S9). These findings support a HUSH-independent role for ZNF638 in suppressing long exon/L1 inclusion.

We also examined SAFB-bound long exons that are already included in mature transcripts in wildtype cells. Among 4,172 SAFB-bound annotated exons ≥1 kb, only 59 (1.4%) exhibited strong TASOR-dependent H3K9me3. These 59 loci showed ∼4.5-fold greater median SAFB occupancy than H3K9me3-negative exons (Figure S10C; Table S9). Conversely, the 72 ZNF638-dependent exon-inclusion events identified above lacked HUSH-dependent H3K9me3 and did not overlap this set. Representative loci similarly separated these outcomes: VCAN and ODF2L underwent ZNF638-dependent exon inclusion without HUSH-dependent H3K9me3, whereas already-included long exons within BOD1L1 and ASPM formed broad ZNF638- and TASOR-dependent H3K9me3 domains (Figure S10A, D). Thus, MSON recognition can direct distinct regulatory outcomes depending on transcript context: normally excluded long exonic sequences are subject to splice suppression, whereas a subset of strongly SAFB-bound, incorporated long exons can instead engage HUSH and nucleate heterochromatin.

### MSON is required for HUSH recruitment to target loci

Together, our ChIRP, RNA-seq, sequence-manipulation and biochemical analyses suggest a hierarchy in which initial SAFB-mediated recognition of RNA-encoded signals is coupled through ZNF638 to HUSH recruitment. To test this model directly, we asked whether ZNF638 and SAFB proteins are required for recruitment of HUSH to target loci. We performed ChIP-seq for MPP8, the HUSH subunit that directly binds H3K9me3 through its chromodomain, in wild-type and mutant cells. Because MPP8 is shared between canonical HUSH and the recently described TASOR2-containing HUSH2 complex, MPP8 occupies distinct classes of genomic loci^28,29^. We therefore defined 494 TASOR-dependent MPP8 loci as high-confidence canonical HUSH targets, the majority of which encompass long exons or L1 elements, consistent with established HUSH target classes^30^ (Figure 5A, Figure S11A).

**Figure 5.**
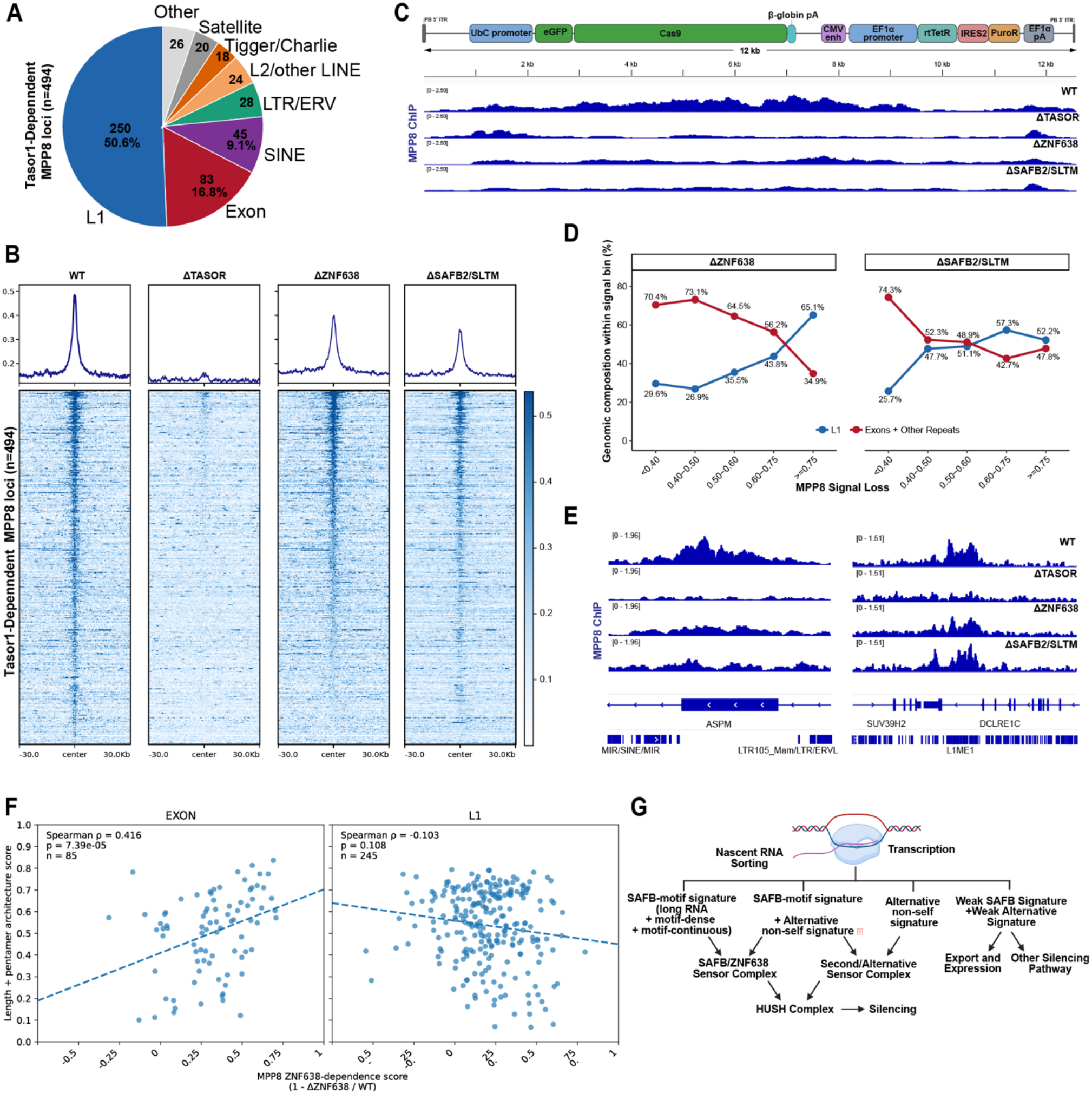
ZNF638 and SAFB proteins contribute to HUSH recruitment at endogenous targets. **(A)** Genomic composition of 494 TASOR-dependent MPP8 loci, defined by MPP8 peak calling in wildtype cells using ΔTASOR cells as the control. Loci are classified according to overlap with long exons, LINE-1 elements, and other genomic features. **(B)** Heatmaps of MPP8 ChIP-seq signal across the 494 TASOR-dependent MPP8 loci in wildtype, ΔTASOR, ΔZNF638, and ΔSAFB2/ΔSLTM cells, sorted by MPP8 signal in ΔZNF638 cells to emphasize the continuum of ZNF638 dependence. **(C)** MPP8 ChIP-seq tracks across the integrated eGFP–Cas9 piggyBac reporter in wildtype, ΔTASOR, ΔZNF638, and ΔSAFB2/ΔSLTM cells. Signal is normalized to total MPP8 ChIP-seq reads for each genotype. The reporter is displayed from the 5′ to 3′ ITR, with the promoter, eGFP, Cas9, and other reporter elements shown to scale. **(D)** Genomic composition of HUSH loci across bins of decreasing SAFB/ZNF638 dependence. Loci were stratified into 5 bins according to the degree of MPP8 signal loss in ΔZNF638 or ΔSAFB2/ΔSLTM cells and classified as LINE-1-associated or non-LINE-1-associated, with long exons and other repeat classes grouped together in the latter category. Values are calculated as (1-[MPP8 coverage in mutant/MPP8 coverage in WT]). For example, a value of 0 means there is no MPP8 coverage signal loss at the peak coordinate in mutant/WT, while a value of 1 means there is complete loss of MPP8 signal at that mutant. **(E)** Representative genome-browser tracks illustrating SAFB/ZNF638-dependent and -independent MPP8 occupancy. A long exon within ASPM is shown as a dependent locus, whereas an intronic L1ME1 element within DCLRE1C is shown as a relatively independent locus. **(F)** Relationship between SAFB pentamer architecture and ZNF638 dependence of MPP8 occupancy at exon (left) and LINE-1 (right) HUSH loci. Each dot represents the transcribed sequence corresponding to a TASOR-dependent MPP8 peak. The SAFB pentamer score integrates motif density, continuity, local enrichment across 250-nt windows, and feature length. ZNF638 dependence is calculated from the relative loss of MPP8 signal in ΔZNF638 cells. **(G)** Model for sequence-dependent sorting of nuclear RNAs toward HUSH-mediated silencing or other fates. RNAs carrying a strong SAFB motif signature are recognized through the SAFB/ZNF638 pathway and recruit HUSH. RNAs carrying both a SAFB signature and an alternative HUSH-targeting signature can engage both recognition pathways, whereas RNAs carrying only the alternative signature recruit HUSH through an as-yet-unidentified recognition machinery. RNAs lacking sufficient recognition signals for either pathway escape HUSH recruitment and remain expressed or may be directed toward other nuclear RNA-surveillance pathways.

As expected, MPP8 occupancy was strongly reduced in ΔTASOR cells (Figure 5B,C). By contrast, loss of ZNF638 or SAFB2/SLTM produced heterogeneous effects, ranging from near-complete loss of MPP8 signal at some loci to little detectable change at others. This heterogeneity was reminiscent of our earlier reporter experiments, which suggested that HUSH silencing of exon-derived constructs was generally more SAFB/ZNF638-dependent, whereas that of L1-derived sequences was more independent. To test whether this distinction extended to endogenous loci, we divided the 494 loci into bins according to the degree of MPP8 signal loss in ΔZNF638 or ΔSAFB2/SLTM cells and examined their composition. Across bins with progressively less MPP8 signal loss, reflecting greater SAFB/ZNF638 independence, the fraction of L1-associated loci increased, whereas exon- and non-L1 repeat-associated loci declined (Figure 5D). Likewise, at the eGFP-Cas9 reporter, MPP8 occupancy was nearly abolished in ΔZNF638 and ΔSAFB2/SLTM cells, closely phenocopying ΔTASOR (Figure 5C). Representative loci further illustrated these distinct behaviors: a long ASPM exon showed SAFB/ZNF638-dependent MPP8 occupancy, whereas an intronic L1ME1 element within DCLRE1C retained MPP8 ChIP signal in ΔZNF638 and ΔSAFB2/SLTM cells (Figure 5E). To independently assess HUSH occupancy at endogenous loci, we also performed ChIP-seq for endogenously FLAG-tagged TASOR. TASOR occupancy also displayed a similar heterogeneous dependence on ZNF638 and SAFBs, consistent with the MPP8 results (Figure S11B).

We next asked whether differences in SAFB/ZNF638-dependent MPP8 occupancy at endogenous targets could be explained by the SAFB motif architecture identified in our reporter experiments. For each MPP8 peak, we calculated a combined SAFB pentamer architecture score integrating length, SAFB-motif density, -motif continuity, and local -motif enrichment across 250-nt windows of the transcribed sequence. At exon-associated loci, the SAFB pentamer architecture score was positively correlated with ZNF638 dependence of MPP8 occupancy, whereas no corresponding relationship was observed at LINE-1-associated loci (Figure 5F). These findings extend the RNA-recognition principles established using engineered reporters to endogenous HUSH targets, demonstrating that the organization of SAFB-associated motifs is linked to selective HUSH recruitment at native chromatin loci. This distinction is consistent with the observation that L1-associated reporters can be additionally targeted by the SAFB/ZNF638-independent HUSH-silencing pathway.

We next examined the spatial relationship between SAFB proteins and HUSH by integrating published SAFB FLASH and PPHLN1 RIP datasets with our MPP8, FLAG-TASOR and H3K9me3 ChIP profiles. At representative endogenous intergenic exonic and L1 loci, SAFB, PPHLN1, MPP8, TASOR and H3K9me3 signals broadly colocalized (Figure S11C-E), while the genetic dependencies of HUSH recruitment and H3K9me3 establishment were consistent with our reporter analysis. Extending this analysis across the 494 canonical HUSH loci revealed similarly broad overlap between SAFB/PPHLN1 and HUSH-associated chromatin. However, when loci were oriented by transcription direction, SAFB and PPHLN1 signals peaked approximately 1.5 kb upstream of maximal MPP8 and TASOR occupancy (Figure S11D). This spatial organization may suggest that SAFB-associated complexes assemble on nascent RNA upstream of maximal HUSH occupancy along the direction of transcription.

We also tested whether disrupting canonical HUSH recruitment alters the genomic distribution of HUSH components. Consistent with previous reports, MPP8 occupancy increased approximately twofold at published HUSH2 targets in ΔTASOR cells, whereas ΔZNF638 produced only a modest increase^28,29^ (Figure S11F). We independently examined FLAG-TASOR occupancy: compared to wildtype cells, ALR satellite repeat loci accounted for the majority of TASOR peaks in ΔZNF638 (Figure S11G). Together, these observations suggest that disruption of the ZNF638-dependent branch of HUSH recruitment may redistribute HUSH components toward alternative genomic targets rather than simply reducing their chromatin occupancy.

## DISCUSSION

Our findings suggest that the MSON complex couples the recognition of intronless and L1-derived RNAs to recruitment of the HUSH complex and heterochromatin formation. We demonstrate that the key features of this pathway involve the presence of dense and continuous SAFB-associated G/A-rich motifs in target RNAs and distinct domains in the ZNF638 subunit of MSON which interact with SAFB proteins and the TASOR subunit of HUSH, respectively. We further show that while the MSON pathway acts at both intronless and L1 targets, L1 targets are also silenced via an MSON-independent mechanism.

The assembly of SAFB proteins and ZNF638 into the MSON complex provides a mechanism for interpreting a complex RNA sequence architecture or “grammar” rather than a single recognition motif. The eight related SAFB-associated G/A-rich pentamers are individually short and widespread. We show that their density, spacing and continuity across an extended RNA distinguish strong substrates from sequences containing isolated motifs. This is consistent with previous work showing that SAFB proteins recognize G/A-rich sequence patterns within L1s and unusually long exons and suppress their inappropriate exonization^17,18^. SAFBs have also been shown to associate with repetitive satellite RNAs and to contribute to heterochromatin organization through RNA-dependent phase-separation behavior^19^.

Our findings reframe the relationship between SAFB proteins and HUSH. Previous studies showed that SAFB proteins act at the post-transcriptional level, suppressing exonization and cryptic processing of L1-containing introns and long exons. The additive effects of SAFB and HUSH co-depletion on L1 expression were interpreted as evidence that these factors act in parallel, at the post-transcriptional and transcriptional levels, respectively^18^. Our identification of a second, SAFB/ZNF638-independent HUSH-targeting pathway provides a potential explanation for this apparent independence. At L1-ORF2 elements, where this alternative recognition mechanism also operates, removing SAFBs or ZNF638 leaves substantial HUSH-dependent silencing intact, potentially accounting for the observed additivity. In contrast, at intronless exonic targets that depend predominantly on the SAFB/ZNF638 pathway, SAFB loss is sufficient to completely disrupt HUSH-dependent silencing and heterochromatin formation.

Our findings further extend the known functions of SAFB proteins by establishing that the SAFB–ZNF638 module is required for both HUSH-dependent heterochromatin formation and HUSH-independent regulation of alternative splicing. These two modes of regulation are not contradictory but may instead reflect differences in RNA processing events. SAFB-bound long exons or L1 sequences within introns may undergo MSON-dependent suppression of cryptic splicing independently of HUSH, whereas intronless long exonic transcripts that are incorporated into mature RNAs without undergoing splice suppression may instead engage MSON to recruit HUSH and promote heterochromatin formation. Thus, the same RNA-recognition machinery may direct either a post-transcriptional or a chromatin-silencing output, depending on transcript context and HUSH engagement.

The unusual architecture of ZNF638 may explain how distributed SAFB-binding events are integrated into a productive signal, and why widespread SAFB pentamers are tolerated in conventional short exons but promote SAFB accumulation across unusually long exons and L1-derived sequences (Figure 6A,B). A potential basis for this length-dependent discrimination may lie in the ZNF638 acidic repeat region, which contains seven related SAFB-binding motifs whose number and organization are conserved across vertebrate evolution, potentially allowing ZNF638 to respond to cumulative SAFB occupancy rather than individual binding events (Figure S7E). In this model, the acidic repeat region may function as a molecular rheostat: sparse SAFB occupancy on short exons would be insufficient to nucleate a stable SAFB-containing RNP, whereas locally dense occupancy across long, motif-rich RNAs could promote higher-order RNP assembly, potentially through cooperative HUSH recruitment (Figure 6A,B). Defining how SAFB occupancy, ZNF638 multivalency and RNP assembly are coupled will require further biochemical, biophysical and structural studies to determine how a critical local concentration of SAFB may be converted into a stable HUSH-recruiting RNP state.

**Figure 6.**
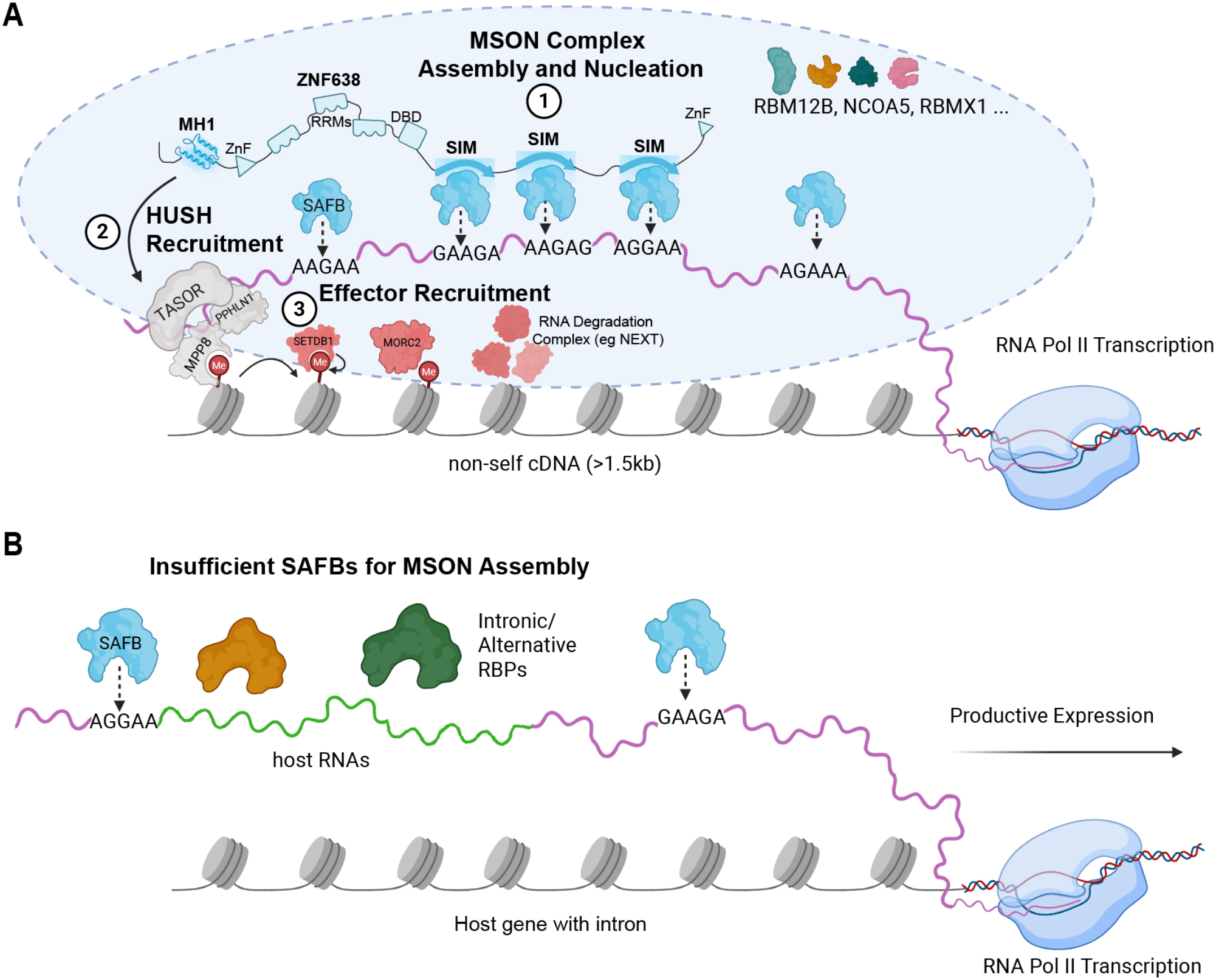
Model for sequence-dependent recognition of non-self RNAs and HUSH recruitment. **(A)** Model of MSON-dependent HUSH recruitment to intronless transcripts. **(1)** Long RNA sequences carrying a dense and continuous SAFB motif signature are recognized by SAFB proteins, promoting assembly and nucleation of the MSON RNA-associated complex, potentially facilitated by multivalent interactions between multiple SAFB proteins and the ZNF638 acidic repeat (AR) region. The ZNF638 AR contains seven SAFB-interacting motifs (SIM), only three of which are shown in the schematic. **(2)** ZNF638 recruits HUSH through interaction of its MH1 domain with TASOR. **(3)** HUSH recruits effectors such as SETDB1, MORC2 and RNA degradation machinery, leading to H3K9me3 deposition, chromatin compaction and RNA degradation, activities that result in silencing of the transcribed locus. The schematic depicts the domain organization of ZNF638, the ZNF638–SAFB and ZNF638–TASOR interactions characterized in this study. Additional ChIRP-identified RNA-binding factors are shown as potential components of a non-self RNP assembly. **(B)** Model for escape of transcripts with a weak SAFB motif signature. Host RNAs with insufficient SAFB motif density, or disrupted motif continuity, fail to assemble an MSON complex, due to insufficient SAFB protein binding. These transcripts instead assemble into alternative RNPs that promote productive expression, thus evading MSON/HUSH recognition pathway.

Increasing SAFB-associated motif content alone is not sufficient to generate strong HUSH substrates across all sequence contexts, suggesting that motif organization, surrounding RNA sequence or additional recognition inputs—potentially involving the three RRMs of ZNF638 or other RNA-binding proteins—may contribute to productive HUSH recruitment. This context dependence may provide an additional explanation for the strong protective effect of introns. While intron insertion can preserve the underlying SAFB-associated motifs, it reduces cumulative motif presentation and may lead to RNP remodeling. In addition to motif disruption, introns, or intervening regions depleted of SAFB motifs, may alter the nuclear partitioning of SAFB-rich segments to prevent the formation of a continuous silencing-competent RNP (Figure 6B). Notably, vertebrate genes are generally organized into short exons separated by much longer introns, whereas many non-vertebrates display the opposite architecture, with relatively long exons separated by short introns. Vertebrate gene architecture and defense mechanisms such as MSON may have co-evolved to preserve recognition of long, uninterrupted viral or retroelement-derived transcripts while allowing host transcripts fragmented into short exons to escape silencing^8,11^. We propose that SAFB proteins may represent an evolutionarily older RNA-processing and surveillance system that was subsequently co-opted for vertebrate heterochromatin formation through the evolution of ZNF638 interfaces that couple SAFB-bound RNAs to HUSH (Figure 6).

The MSON pathway accounts for only one branch of HUSH recognition. Exon-associated HUSH loci predominantly rely on this pathway, whereas LINE-1 ORF2-derived sequences can additionally engage a second, comparatively MSON-independent recognition mechanism. This second pathway may respond to features associated with the unusual adenine-rich composition of ORF2 independently of the G/A-rich SAFB pentamers, although its precise sequence grammar and molecular sensor remain unknown. Our demonstration that the PPHLN1 subunit of HUSH remains associated with LINE-1 ORF2 RNA independently of TASOR (Figure S1F) suggests that the MSON-independent pathway may involve contacts between PPHLN1, or associated factors, with RNA. This observation also provides an explanation for the weak association of SAFB proteins with TASOR in cells lacking ZNF638. The presence of two recognition pathways in ORF2 also provides an explanation for why previous genetic screens using ORF2 reporters may have missed their upstream sensors: disrupting either pathway alone can leave sufficient recognition through the other to maintain HUSH silencing. Redundancy among SAFB-family proteins creates an additional layer of buffering within the SAFB pathway. By separating these recognition activities at the sequence and genetic levels, our study provides the tools to dissect each pathway independently.

Our findings suggest that a sequence encoded grammar, read by the MSON complex leading to HUSH recruitment via its ZNF638 subunit, couples non-self RNA recognition to heterochromatin formation. Together with previous findings, our results should provide a basis for predicting which endogenous viral or synthetic sequences will engage HUSH-silencing, thus allowing the rational redesign of genes to achieve desired expression and epigenetic states without altering their encoded proteins. Overcoming unpredictable transgene silencing, for example, could address a fundamental bottleneck across basic research, biotechnology, therapeutic cell engineering and gene therapy.

## LIMITATIONS OF STUDY

Functional redundancy among SAFB family proteins and the inability to recover ΔSAFB1 clones in HEK293T cells prevented the generation of ΔSAFB1/SAFB2/SLTM triple-deletion cells. Although ΔSAFB2/SLTM cells exhibited silencing defects similar to those of ΔZNF638 cells, they retain SAFB1 and therefore may not fully recapitulate the combined loss of all three SAFB proteins. ΔZNF638 cells likely provide a more complete functional disruption of the MSON-dependent HUSH-silencing pathway.

## MATERIALS AND METHODS

### Cell culture

HEK293T cells were cultured in DMEM supplemented with 10% fetal bovine serum (FBS) and 1× penicillin–streptomycin at 37 °C with 5% CO₂. Cells were routinely tested for mycoplasma contamination and were negative.

### CRISPR generation of knockout and FLAG-tagged cell lines

CRISPR–Cas9-mediated genome editing was used to generate ΔTASOR, ΔZNF638, ΔSAFB2 and ΔSAFB2/ΔSLTM cell lines. CRISPR sgRNAs targeting individual genes were designed using CHOPCHOP^31^ and cloned into a Cas9–GFP expression plasmid (Addgene plasmid #17945), allowing expression of the sgRNA and Cas9–GFP from the same vector. HEK293T cells at approximately 50–70% confluency were transfected using Lipofectamine 2000 and cultured for 1–2 days. GFP-positive cells were then single-cell sorted into 96-well plates using a Sony SH800 cell sorter. Clonal populations were expanded and screened by PCR for genomic deletions, rearrangements or small out-of-frame mutations. Candidate knockout clones were subsequently validated by western blotting for loss of the corresponding protein.

For endogenous 1xFLAG tagging of TASOR, the Cas9–GFP/sgRNA construct and an unmodified single-stranded DNA Ultramer donor (Integrated DNA Technologies) were co-transfected into wildtype, ΔZNF638 and ΔSAFB2/ΔSLTM cells. GFP-positive cells were single-cell sorted and clonally expanded as described above. Candidate clones were screened by PCR, and correct integration was confirmed by amplicon sequencing (Quintara Biosciences).

### siRNA-mediated depletion of SAFB-family proteins

For transient depletion of SAFB-family proteins, cells were seeded at low confluency and transfected with Silencer Select siRNAs targeting SAFB1 (Thermo Fisher Scientific, s12452), SAFB2 (s18599), or SLTM (s36384) using Lipofectamine RNAiMAX (Thermo Fisher Scientific). For combined depletion, a combined siRNA pool was made and added at a final concentration of 5 nM. A non-targeting Silencer Select siRNA was used as the negative control. Reporter-expressing cells were maintained for 5 days after transfection before analysis, as reproducible reporter de-repression was not observed at earlier time points.

### Western blotting

Cells were washed with cold PBS, collected and lysed in Pierce lysis buffer supplemented with protease inhibitors. Laemmli SDS sample buffer was added to the lysates, and samples were heated at 90 °C for 10 min. Equal amounts of protein were separated by SDS–PAGE and transferred to PVDF membranes. Membranes were blocked in 5% milk in TBST for 1 h at room temperature and incubated with primary antibodies overnight at 4 °C. After washing, membranes were incubated with the appropriate HRP-conjugated secondary antibodies, and proteins were detected by chemiluminescence.

Primary antibodies used were anti-ZNF638 (Sigma-Aldrich, clone 4C19 ZooMAb, ZRB1186), anti-SAFB2 (Santa Cruz Biotechnology, sc-514963), anti-SLTM (Invitrogen, PA5-59154). Anti-GAPDH and anti-α-tubulin antibodies were used as loading controls where indicated.

### Construction of piggyBac reporter plasmids

Sequences of interest were amplified by PCR and assembled into pENTR entry vectors using Gibson assembly. The pENTR reporter backbone we created contained a UBC promoter that drives expression of a Kozak–eGFP cassette followed by a stop codon. The pENTR vectors were cloned in DH5α cells. Sequences tested for HUSH-dependent silencing were cloned downstream of the eGFP stop codon. Entry constructs were subsequently transferred into piggyBac destination vectors by Gateway cloning using LR Clonase II (Thermo Fisher Scientific). The resulting piggyBac reporters contained the UBC promoter, Kozak–eGFP cassette, stop codon, sequence of interest and polyadenylation signal. For gateway cloning, STBL3 cells were used.

Template sequences were obtained from plasmids available through Addgene, the Arizona State University Plasmid Repository, or existing plasmids from the Moazed laboratory. The plasmid containing the original ORF2 sequence was a gift from Joanna Wysocka. Synthetic sequences were designed using custom computational algorithms and AI-assisted approaches according to the requirements of individual constructs and synthesized by Azenta Life Sciences (GENEWIZ), Twist Bioscience or IDT. All newly generated constructs were verified by whole-plasmid Nanopore sequencing (Quintara Biosciences).

### Generation of reporter cell lines

Reporter constructs were stably integrated using the piggyBac transposon system using a homemade transposase vector. Briefly, HEK293T cells were plated in 24-well plates and co-transfected with piggyBac transposase and transposon plasmids at transposase:transposon ratios ranging from 1:2.5 to 1:5 using Lipofectamine 2000. Three days after transfection, cells were subjected to selection with 2.5 µg ml⁻¹ puromycin or 5 µg ml⁻¹ blasticidin, as appropriate, and maintained under selection for approximately 2 weeks. Unless otherwise indicated, independent biological replicates represent independently generated mixed cell populations obtained following de novo reporter integration and antibiotic selection.

### Flow cytometry analysis

Reporter expression was measured by flow cytometry using an Attune NxT Flow Cytometer (Thermo Fisher Scientific). Briefly, cells were dissociated with trypsin to generate single-cell suspensions, neutralized with culture medium and transferred to 96-well plates for analysis. Cells were sequentially gated for viable cells and singlets, and GFP fluorescence was quantified within the resulting population. Flow cytometry data were analyzed using FlowJo.

### RNA isolation and RT–qPCR

Total RNA was extracted using TRIzol and chloroform and purified using the Zymo Research RNA Clean & Concentrator kit. RNA was DNase-treated and repurified before reverse transcription using the NEB LunaScript RT SuperMix. The resulting cDNA was diluted and analyzed by qPCR using a QuantStudio Real-Time PCR System (Thermo Fisher Scientific). Relative RNA abundance was calculated using the ΔΔCt method, with GAPDH mRNA as the endogenous reference gene and wildtype cells as the calibrator. Relative expression was expressed as log2 fold change compared with wildtype cells.

### ChIRP-MS and ChIRP-RT-qPCR

ChIRP was performed essentially as described^32^, with the protein elution and recovery procedure adapted from the Xist ChIRP–MS protocol^33^. Antisense biotinylated DNA oligonucleotides targeting eGFP–Cas9 or LINE-1 ORF2 RNA were designed using custom computational scripts and synthesized by Integrated DNA Technologies (IDT). Approximately 30–40 probes spanning the length of each target RNA were divided into two independent sets comprising alternating odd- and even-numbered probes. GAPDH mRNA probe set C was used as a negative control and for normalization of ChIRP–MS peptide enrichment. ChIRP probe sequences are provided in Supplementary Table 10.

For each ChIRP lysate, cells from approximately 15–20 confluent 15-cm dishes were trypsinized, neutralized with culture medium and collected in 50 mL tubes. Cells were crosslinked with 3% formaldehyde in PBS for 30 min at room temperature, and crosslinking was quenched with 125 mM glycine for 5 min. Cells were washed with cold PBS, pelleted, snap-frozen in liquid nitrogen and stored at −80 °C until use. Crosslinked cell pellets were resuspended in ChIRP lysis buffer (50 mM Tris-HCl, pH 7.0, 10 mM EDTA and 1% SDS) supplemented with protease inhibitors, 1 mM PMSF and RNase inhibitor. Lysates were sonicated using a Covaris E220 until the initially opaque lysate became clear. Sonication typically required prolonged processing of several hours for each sample and was continued until complete clarification to prevent precipitation during the RNA hybridization step. Sonicated lysates were clarified by centrifugation at 16,100 × g for 10min at 4 °C, aliquoted, snap-frozen in liquid nitrogen and stored at −80 °C until use.

Before probe hybridization, approximately 1% of each lysate was retained as RNA input for ChIRP–RT–qPCR. The remaining lysate was divided among the indicated probe conditions. Lysate was combined with two volumes of hybridization buffer (750 mM NaCl, 1% SDS, 50 mM Tris-HCl, pH 7.0, 1 mM EDTA, 15% formamide and RNase inhibitor) and 100 pmol of the indicated biotinylated probe set per mL of lysate. Probe hybridization was performed for 4 h at 37 °C with gentle rotation. Dynabeads MyOne Streptavidin C1 beads were then added, and samples were incubated for an additional 30 min at 37 °C with rotation. Beads were recovered magnetically and washed five times for 5 min at 37 °C with pre-warmed ChIRP wash buffer (2 × SSC and 0.5% SDS).

For ChIRP–RT–qPCR, an aliquot of the post-ChIRP beads was reserved for RNA recovery. Input and bead-bound RNA were released by proteinase K treatment, extracted using TRIzol and chloroform, purified using Qiagen RNAeasy RNA cleanup columns and DNase-treated according to manufacturer’s instructions. Reverse transcription and qPCR were performed as described above. RNA recovery was calculated as percent input.

For ChIRP–MS, proteins were eluted from the streptavidin beads using biotin elution buffer (12.5 mM biotin, 7.5 mM HEPES pH 7.5, 75 mM NaCl, 1.5 mM EDTA, 0.15% SDS, 0.075% Sarkosyl and 0.02% sodium deoxycholate) by incubation for 20 min at room temperature followed by 10 min at 65 °C. Beads were eluted twice and eluates were pooled. Proteins were precipitated by addition of one-quarter volume TCA and incubation overnight at 4 °C. Protein pellets were recovered by centrifugation at 16,000 × g for 30 min at 4 °C, washed with cold acetone, centrifuged again and briefly air-dried before mass-spectrometry processing^34–36^.

### Affinity purification of ZNF638 and TASOR

ZNF638–3×FLAG and TASOR–3×FLAG constructs were cloned into piggyBac vectors and stably integrated into ΔZNF638 and ΔTASOR cells, respectively. Stable cell populations were validated for functional rescue before use in IP–MS experiments. For each IP sample, cells from five confluent 15-cm dishes were washed with cold PBS, collected by scraping and pooled.

Cells were lysed in IP lysis buffer (25 mM Tris-HCl, pH 7.4, 150 mM NaCl, 1 mM EDTA, 1% NP-40, 5 mM MgCl2 and 5% glycerol) supplemented immediately before use with fresh protease inhibitors and 1 mM PMSF. Lysates were incubated on ice for 1 h in the presence of Benzonase and subsequently clarified by centrifugation. FLAG-tagged proteins were affinity purified using Anti-FLAG M2 Magnetic Beads (Sigma-Aldrich, M8823) for at least 4 h at 4 °C with rotation.

Beads were washed four times. The first two washes were performed using detergent-containing IP lysis buffer, and the final two washes using the same buffer without NP-40 to minimize detergent carryover into mass spectrometry samples. Bound proteins were eluted twice with 0.5 M ammonium hydroxide. Eluates were pooled and dried using a SpeedVac. Dried samples were subsequently processed for mass spectrometry^34–36^.

### Mass Spectrometry

#### Protein digestion and preparation of mass spectrometry analysis

The samples were digested in 100 µL of 100 mM EPPS, pH 8.5 and at 37 °C with trypsin at a 100:1 protein-to-protease ratio overnight. The samples were desalted via StageTip, dried via vacuum centrifugation, and reconstituted in 5% acetonitrile, 5% formic acid for LC-MS/MS processing^34^.

#### Mass spectrometric data collection

Mass spectrometry data were collected using an Exploris 480 mass spectrometer (Thermo Fisher Scientific, San Jose, CA) coupled with a Proxeon 1200 Liquid Chromatograph (Thermo Fisher Scientific). Peptides were separated on a 100µm inner diameter microcapillary column packed with ∼25cm of Accucore C18 resin (2.6 µm, 150 Å, Thermo Fisher Scientific) using a 90min gradient or a 50cm µPAC cartridge using a 60 min gradient. We loaded ∼1µg onto the column.

The linear gradient consisted of 3 to 22% acetonitrile in 0.125% formic acid with a flow rate of 350 nL/min. The scan sequence began with an Orbitrap MS1 spectrum with the following parameters: resolution 60,000, scan range 350−1350Th, automatic gain control (AGC) target “standard”, maximum injection time “auto”, RF lens setting 50%, and centroid spectrum data type. We selected the top twenty precursors for MS2 analysis which consisted of HCD high-energy collision dissociation with the following parameters: resolution 15,000, AGC was set at “standard”, maximum injection time “auto”, isolation window 1.2Th, normalized collision energy (NCE) 28, and centroid spectrum data type. In addition, unassigned and singly charged species were excluded from MS2 analysis and dynamic exclusion was set to 90s. Each sample was run twice, once with a FAIMS compensation voltage (CV) set of −40/−60/−80V, and the second with a CV set of −30/−50/−70V. A 1s TopSpeed cycle was used for each CV.

#### Mass spectrometric data analysis

Mass spectra were processed using a Comet-based in-house software pipeline. MS spectra were converted to mzXML using a modified version of ReAdW.exe. Database searching included all entries from the humanUniProt database (downloaded September 2023), which was concatenated with a reverse database composed of all protein sequences in reversed order. Searches were performed using a 50-ppm precursor ion tolerance. Product ion tolerance was set to 0.03 Th. Oxidation of methionine residues (+15.9949 Da) was set as a variable modification.

Peptide spectral matches (PSMs) were altered to a 1% FDR^34,35^. PSM filtering was performed using a linear discriminant analysis, as described previously^36^, while considering the following parameters: XCorr, ΔCn, missed cleavages, peptide length, charge state, and precursor mass accuracy. Peptide-spectral matches were identified, quantified, and collapsed to a 1% FDR and then further collapsed to a final protein-level FDR of 1%. Furthermore, protein assembly was guided by principles of parsimony to produce the smallest set of proteins necessary to account for all observed peptides. Spectral counts were then extracted and the data were subsequently analyzed in Microsoft Excel.

For RNA ChIRP–MS, protein-enrichment tables were imported into RStudio and proteins annotated as contaminants were excluded. Protein enrichment for each target-RNA pulldown was calculated relative to the GAPDH control ChIRP and expressed as log2(target RNA/GAPDH) peptide enrichment. The two independent, non-overlapping ChIRP probe sets were analyzed separately, and enrichment values from the two probe sets were plotted against one another to assess reproducibility. Proteins with log2 enrichment >2 relative to GAPDH in both probe sets were highlighted as strongly enriched. For Supplementary Table 4, the probe set C GAPDH mRNA from ΔTASOR cells had unusually low peptide numbers. Therefore, normalization for the eGFP-ORF2 ChIRP peptide enrichment in ΔTASOR cells was done using the GAPDH mRNA ChIRP from the wildtype cells.

For FLAG IP–MS, protein-abundance values were averaged across biological replicates within each condition and enrichment was calculated as log2[(mean FLAG IP+1)/(mean control+1)]. For comparisons of TASOR-associated proteins between wildtype and ΔZNF638 cells, enrichment relative to the corresponding control was calculated independently for each genotype, and the difference in normalized enrichment was calculated between genotypes. Statistical significance was assessed using two-sample t-tests on replicate protein-abundance values. Data were processed and visualized in RStudio.

### Recombinant protein expression, purification, and in-vitro binding assays

Recombinant fragments of TASOR, ZNF638, and SAFB were expressed in *E. coli* BL21-Codon Plus as 8×His- or GST-tagged proteins. TASOR and ZNF638 fragments were unstable when expressed as His-tagged proteins alone and were subsequently expressed as His-POI-SUMO fusion proteins. Cultures of 0.5-1 L were grown at 37 °C to an OD600 of approximately 0.6–0.8, induced with 0.2 mM IPTG, and subsequently incubated at either 20 °C for 4 h or 16 °C overnight. Cells were harvested by centrifugation at 5,000 × g for 10 min at 4 °C.

For purification of His-tagged and His-SUMO-tagged proteins, cell pellets were resuspended in ice-cold lysis buffer (50 mM HEPES pH 7.5, 500 mM NaCl, 30 mM imidazole, 10% glycerol, 1 mM TCEP, 1 mM PMSF, and protease inhibitor cocktail (Roche)). Cells were disrupted by tip sonication on ice, and lysates were clarified by centrifugation at 16,000 × g for 20–30 min at 4 °C. Clarified lysates were incubated with Ni-NTA resin for 1 h at 4 °C with rotation. The lysate-resin mixture was then transferred to gravity-flow columns and washed five times with one column volume wash buffer (50 mM HEPES pH 7.5, 300 mM NaCl, 50 mM imidazole, 1 mM MgCl2, 10% glycerol, 1 mM TCEP, 1 mM PMSF, and protease inhibitor cocktail). Bound proteins were eluted with elution buffer (50 mM HEPES pH 7.5, 300 mM NaCl, 300 mM imidazole, 1 mM MgCl2, 10% glycerol, 1 mM TCEP, 1 mM PMSF, and protease inhibitor cocktail). Purified proteins were aliquoted and stored at −80 °C before use in binding assays.

For purification of GST-tagged proteins, cell pellets were lysed in B-PER bacterial protein extraction reagent (Thermo Fisher Scientific) supplemented with 300 mM NaCl, 10% glycerol, 1 mM TCEP, 1 mM PMSF, and protease inhibitor cocktail. Lysates were clarified by centrifugation at 16,000 × g for 20–30 min at 4 °C and incubated with 50-100 µL glutathione affinity resin (Cytiva) for 45–60 min at 4 °C with rotation. The resin was washed 4 times with 1 mL GST wash buffer (50 mM HEPES pH 7.5, 300 mM NaCl, 10% glycerol, and 1 mM TCEP). GST-fusion proteins were retained on the glutathione resin for subsequent binding assays.

For in vitro binding assays, purified His- or His-SUMO-tagged prey proteins were incubated with GST-fusion proteins immobilized on glutathione resin for 1h at 4 °C in approximately 300 µL binding buffer (50 mM HEPES pH 7.5, 100 mM NaCl, 10% glycerol, and 1 mM DTT). Following incubation, the resin was washed 3 times with 500 µL of the same buffer, and bound proteins were analyzed by SDS–PAGE and Coomassie staining.

### AlphaFold3 structure prediction

Protein–protein interaction models were generated using AlphaFold3 through the Google DeepMind AlphaFold Server^37^. Amino acid sequences corresponding to the indicated protein fragments were also submitted as separate protein chains. The complete prediction output was downloaded, and the predicted structures and predicted aligned error (PAE) plots were used for analysis. Structural models were visualized and processed using UCSF ChimeraX^38^.

### SAFB pentamer-motif maps

SAFB pentamer motif maps were generated using a custom Python script. Sequences were scanned for the eight SAFB-associated pentamers (GAAGA, AAGAA, AGAAG, AGAAA, GAAAA, AAGAG, AGGAA and AAAGA), and the position of each motif occurrence was plotted along the corresponding sequence. Overlapping motif occurrences were retained for the analyses shown. Motif positions are displayed relative to nucleotide position, with each pentamer plotted separately and total motif counts indicated. For reporter sequences, the position of the eGFP stop codon is indicated by a dashed line.

### SAFB motif disruption, maximization and sequence optimization

SAFB-associated motifs were modified using distinct sequence-engineering strategies. For motif-disruption reporters, G residues within the indicated SAFB-associated pentamers were substituted with C residues. For the Cas9 trimer-mutant reporter, occurrences of the related GAA, AGA and AAG trimers were similarly disrupted by G-to-C substitutions. These constructs were designed specifically to disrupt SAFB-associated motifs and were not constrained to preserve the encoded amino acid sequence. SAFB motif-maximized versions of PELP1, OPLAH and WDR90 were generated by synonymous sequence redesign to maximize SAFB motif content to their mathematical limits while preserving the encoded amino acid sequence.

For protein-preserving sequence optimization, the Cas9–GFP coding sequence was redesigned using a custom AI-assisted computational approach to disrupt SAFB pentamer motifs and reduce continuous SAFB motif architecture while preserving the encoded amino acid sequence. Synonymous substitutions were iteratively evaluated subject to several sequence constraints. Motifs were retained when no synonymous substitution could disrupt the motif without altering the encoded protein, when disruption would generate a new adjacent SAFB pentamer, or when the resulting sequence would generate an adenine stretch of ≥7 nucleotides, which was avoided because of its potential effects on translation. The resulting optimized Cas9–GFP sequence was synthesized and experimentally evaluated for HUSH-dependent silencing.

### ChIP-qPCR and ChIP-seq

Chromatin immunoprecipitation was performed using the in-house Moazed laboratory mammalian ChIP protocol. One 15-cm dish of cells was used for each biological replicate, corresponding to approximately 10–20 million cells. Cells were crosslinked with 1% formaldehyde in PBS for 10 min at room temperature and quenched with 125 mM glycine for 5 min. Cells were collected by scraping, washed in ice-cold PBS, and lysed for 15 min on ice in hypotonic lysis buffer (20 mM HEPES-KOH, pH 7.9, 10 mM KCl, 0.5 mM spermidine, 0.1% Triton X-100 and 20% glycerol, supplemented with protease inhibitors). Cells were Dounce-homogenized, and nuclei were pelleted and resuspended in sonication buffer (10 mM Tris-HCl, pH 7.5, 1 mM EDTA and 0.1% SDS, supplemented with protease inhibitors). Chromatin was fragmented using a Covaris E220 for approximately 400–500 seconds per sample to a median fragment size of approximately 300–500 bp.

Sonicated chromatin was diluted with equal volume of 2× ChIP buffer (50 mM HEPES-KOH, pH 7.9, 280 mM NaCl, 1 mM EDTA, 2% Triton X-100, 0.2% sodium deoxycholate and 0.1% SDS, supplemented with protease inhibitors), snap-frozen in liquid nitrogen and stored at −80 °C until use. For each ChIP sample, 25 µL of protein A or G magnetic beads were pre-incubated with antibodies against MPP8 (7 µL, Proteintech, 16796-1-AP), H3K9me3 (2 µL, Abcam, ab8898), or FLAG (7 µL, Sigma-Aldrich, F1804), as appropriate, for at least 1 h at 4 °C. Antibody-bound beads were then incubated with chromatin overnight at 4 °C with rotation. Before immunoprecipitation, 2% of each sonicated chromatin sample was retained as the corresponding input.

The following day, beads were sequentially washed twice with 500 µL of 1x ChIP buffer (25 mM HEPES-KOH, pH 7.9, 140 mM NaCl, 1 mM EDTA, 1% Triton X-100, 0.1% sodium deoxycholate and 0.1% SDS), high-salt buffer (50 mM HEPES-KOH, pH 7.9, 500 mM NaCl, 1 mM EDTA, 1% Triton X-100, 0.1% sodium deoxycholate and 0.1% SDS), low-salt buffer (20 mM HEPES-KOH, pH 7.9, 250 mM LiCl, 1mM EDTA, 0.5% NP-40, 0.5% sodium deoxycholate and 0.1% SDS), and TE buffer (50 mM Tris-HCl, pH 8.0, 1 mM EDTA). Chromatin was eluted from the beads at 65 °C with shaking in 250 µL ChIP elution buffer (50 mM Tris-HCl, pH 8.0, 100 mM NaHCO3, 1 mM EDTA and 1% SDS). The 2% input samples were then processed in parallel with the immunoprecipitated samples. NaCl was added to a final concentration of approximately 200mM, and crosslinks were reversed for at least 6 h at 65 °C. Samples were subsequently treated with 2 µL of RNase A (Thermo Fisher Scientific) for 1 h at 37 °C and 5 µL of proteinase K for 1 h at 55 °C. ChIP and input DNA were purified using the Zymo Research ChIP DNA Clean & Concentrator kit.

For ChIP–qPCR, purified ChIP DNA and the corresponding 2% input DNA were analyzed using a QuantStudio Real-Time PCR System (Thermo Fisher Scientific), and enrichment was calculated as percent input. Data were analyzed manually and using GraphPad Prism, with statistical significance between genotypes assessed by ordinary one-way ANOVA.

For ChIP–seq, sequencing libraries were prepared from purified H3K9me3, MPP8 and FLAG–TASOR ChIP DNA using the NEBNext Ultra II DNA Library Prep Kit according to the manufacturer’s instructions. Matched input libraries were prepared and sequenced for all H3K9me3 ChIP–seq samples. H3K9me3 ChIP–seq and matched input libraries from wildtype, ΔTASOR and ΔZNF638 cells were sequenced by Azenta Life Sciences (GENEWIZ) on an Illumina NovaSeq X Plus using 150 bp paired-end sequencing (2×150bp). H3K9me3 ChIP–seq and matched input libraries from ΔSAFB2/ΔSLTM cells, together with MPP8 and FLAG–TASOR ChIP–seq libraries, were sequenced at the Bauer Core Facility at Harvard University on an Illumina NovaSeq X using 150 bp paired-end sequencing (2 × 150bp).

### ChIP–seq data processing and analysis

#### Read alignment and signal-track generation

Computational analyses were performed on the Harvard Medical School O2 High Performance Computing Cluster. Paired-end FASTQ reads were adapter-trimmed using Cutadapt^39^ v5.2 and aligned to the human hg38 reference genome using Bowtie2^40^ v2.5.4 with --very-sensitive --no-mixed --no-discordant --dovetail -I 10 -X 1500. Alignments were processed using SAMtools^41^ v1.21 to generate duplicate-removed BAM files representing either all mapped reads or properly paired reads filtered at MAPQ≥30. Unless otherwise indicated, downstream quantitative analyses used all-mapped, duplicate-removed reads without MAPQ filtering to retain reads mapping to repetitive HUSH-associated regions. CPM-normalized bigWig files were generated from all-mapped, duplicate-removed BAM files using deepTools^42^ bamCoverage and used for quantitative analyses and IGV^43^ genome-browser visualization.

For visualization of MPP8 occupancy across the integrated eGFP–Cas9 reporter, a custom Bowtie2 reference corresponding to the complete piggyBac reporter sequence from the 5′ to 3′ inverted terminal repeat (ITR) was generated. Trimmed paired-end reads were aligned to this reference using Bowtie2 with --very-sensitive --no-mixed --no-discordant --dovetail -I 10 -X 1500. Properly paired primary alignments were retained, and reporter coverage was normalized to the total number of original paired-end reads in the corresponding sequencing library and expressed as mapped fragments per million total read pairs. Reporter tracks were visualized across the ITR-to-ITR sequence with reporter elements displayed to scale.

#### Peak calling and definition of HUSH loci

MPP8 and FLAG–TASOR peaks were called using MACS3 in broad-peak mode^44^. TASOR-dependent MPP8 peaks were identified independently for each biological replicate by calling wildtype MPP8 ChIP–seq against the corresponding ΔTASOR MPP8 ChIP–seq sample using duplicate-removed, properly paired BAM files (BAMPE, --broad, --broad-cutoff 0.10, q<0.01). Peaks with fold enrichment <2 or widths <500 bp were removed. Peaks identified in either biological replicate were combined by union and overlapping intervals were merged. Broad genomic regions showing unusually high MPP8 signal across multiple samples were independently evaluated using IgG CUT&RUN datasets. Regions showing similarly elevated IgG background were classified as nonspecific. The following hg38 intervals were excluded: chr3:83,443,484–91,021,207; chr7:58,095,774–60,937,681 and chr7:128,387,327–159,345,973; chr9:79,128,705–79,954,307 and chr9:80,100,783–80,199,637; chr11:50,999,999–54,200,000; chr13:61,047,895–95,193,816; chr17:15,792,096–19,416,025; and chr18:13,031,954–42,540,431. Peaks overlapping these regions were removed using BEDTools^45^, yielding 494 TASOR-dependent MPP8 loci after filtering.

FLAG–TASOR peaks in wildtype and ΔZNF638 cells were called independently for each biological replicate using the untagged sample as the control and the same broad-peak MACS3 parameters described above. For each genotype, peaks supported by both biological replicates were retained, the same high-background genomic regions were excluded, and peaks were filtered for ≥2-fold enrichment and ≥500 bp length. This yielded 324 reproducible wildtype FLAG–TASOR loci.

Published HUSH2 loci from K562 cells were obtained from Jensvold et al. (2024; GEO GSE234279)^28^. MPP8 peaks were called independently in each ΔTASOR biological replicate using MACS3 broad-peak calling with the same parameters and filtering criteria described above, but without a control sample. ΔTASOR MPP8 peaks overlapping published HUSH2 loci were retained using BEDTools, yielding 92 HUSH2-associated ΔTASOR MPP8 loci for downstream analysis.

#### MPP8 occupancy and genomic classification

MPP8 occupancy at each of the 494 TASOR-dependent loci was quantified over the peak coordinates from all-mapped, duplicate-removed, CPM-normalized bigWig files. MPP8 signal was calculated independently for each biological replicate and averaged within genotype. ZNF638 dependence was calculated as 1−(MPP8 signal_ΔZNF638/MPP8 signal_WT), and SAFB2/SLTM dependence as 1−(MPP8 signal_ΔSAFB2_ΔSLTM/MPP8 signal_WT), using replicate-averaged MPP8 signal.

For analysis of genomic composition across the continuum of ZNF638 or SAFB2/SLTM dependence, loci were divided according to relative MPP8 signal loss into five bins. Loci were annotated by overlap with GENCODE v49 exons and hg38 RepeatMasker annotations using BEDTools and classified as LINE-1, exon or other-repeat associated. For loci overlapping both an exon and a LINE-1 element, the longer overlapping genomic feature determined the classification. Computational processing was performed on O2 and resulting data were visualized in RStudio.

#### Heatmaps, aggregate profiles and published datasets

Heatmaps and aggregate profiles were generated using deepTools computeMatrix and plotHeatmap. CPM-normalized bigWig files from biological replicates were averaged where indicated. Loci were centered on the TASOR-dependent MPP8 peak coordinates and sorted according to the ChIP–seq signal specified for each analysis. Genome-browser tracks were visualized using IGV.

Published SAFB1 FLASH bigWig files were obtained from Ilık et al. (2024; GEO GSE223263)^18^; (FLASH subseries GSE223253) and published PPHLN1 RIP–seq data were obtained from Seczynska et al. (2022; GEO GSE181113)^11^. Heatmaps of these datasets together with MPP8, FLAG–TASOR and H3K9me3 ChIP–seq signal were generated across the TASOR-dependent MPP8 loci using deepTools. For strand-oriented aggregate analyses, loci were oriented according to transcriptional direction before signal calculation.

#### SAFB pentamer architecture analysis at endogenous loci

For SAFB pentamer architecture analysis, the 494 TASOR-dependent MPP8 loci were classified by overlap with GENCODE v49 exons and hg38 RepeatMasker LINE-1 elements. In contrast to the genomic-composition analysis above, loci overlapping both an exon and a LINE-1 element were excluded to generate mutually exclusive classes. This resulted in 85 exon-associated and 245 LINE-1-associated loci, with 57 mixed exon/LINE-1 loci excluded. For each locus, the corresponding exon or LINE-1 sequence was oriented according to the GENCODE transcript strand or RepeatMasker strand, respectively, with minus-strand sequences reverse-complemented before analysis.

The eight SAFB-associated pentamers (GAAGA, AAGAA, AGAAG, AGAAA, GAAAA, AAGAG, AGGAA and AAAGA) were analyzed using a custom script. A SAFB pentamer architecture score integrating motif density, local enrichment across 250-nt windows and motif continuity was calculated for each sequence and combined with feature length. Scores were percentile-normalized independently within exon and LINE-1 classes. Associations between the resulting length-plus-architecture score and MPP8 dependence were assessed using Spearman correlation.

### RNA sequencing

Total RNA was isolated from wildtype, ΔTASOR and ΔZNF638 cells using the RNeasy kit (Qiagen). Two independent biological replicates were prepared for each genotype. Ribosomal RNA was depleted using the NEBNext rRNA Depletion Kit v2 (Human/Mouse/Rat) with RNA Sample Purification Beads (New England Biolabs, E7405S) according to the manufacturer’s instructions.

Strand-specific RNA-seq libraries were prepared from rRNA-depleted RNA using the NEBNext Ultra II Directional RNA Library Prep Kit for Illumina (New England Biolabs, E7765S) according to the manufacturer’s instructions. Briefly, rRNA-depleted RNA was fragmented and random-primed, followed by first- and second-strand cDNA synthesis and directional library construction. Libraries were pooled and sequenced by Azenta Life Sciences (GENEWIZ) on an Illumina NovaSeq X Plus using 150 bp paired-end sequencing (2×150 bp).

### RNA-seq data processing

#### Gene differential-expression analysis

Computational analyses were performed on the Harvard Medical School O2 High-Performance Computing Cluster. Paired-end FASTQ reads were adapter-trimmed using Cutadapt and aligned to the human GRCh38 reference genome using STAR^46^ v2.7.11b with GENCODE v49 gene annotations. Gene-level read counts were generated using featureCounts^47^ (Subread v2.1.1) in paired-end, reverse-stranded mode, with reads assigned to annotated exons and grouped by gene_id. Multimapping reads were excluded from gene-level counting.

Differential gene expression was analyzed using DESeq2^48^ with two independent biological replicates each for wildtype, ΔZNF638 and ΔTASOR cells. Genes with fewer than 10 total counts across all samples were excluded before analysis. ΔZNF638 and ΔTASOR cells were each compared independently with wildtype cells. Genes with an adjusted P value <0.05 and an absolute log2 fold change ≥1 were considered significantly differentially expressed. Variance-stabilized expression values were used for principal-component and sample-correlation analyses. Differential-expression results were processed and visualized in R, including generation of volcano plots using ggplot2.

#### Repetitive-element differential-expression analysis

For transposable-element analysis, trimmed reads were separately aligned to GRCh38 using STAR v2.7.11b with multimapping enabled, allowing up to 100 reported alignments per read. Gene and repeat-family expression was quantified and differential expression analyzed using TEtranscripts^49^ in multi-mapping and reverse-stranded mode, using GENCODE v49 gene annotations and hg38 RepeatMasker-derived transposable-element annotations. ΔZNF638 and ΔTASOR cells were each compared independently with wildtype cells using two biological replicates per genotype.

TEtranscripts differential-expression results were imported into R and repeat families with adjusted P<0.05 and |log2 fold change|≥0.5 were considered significantly differentially expressed. Volcano plots were generated using ggplot2, with log2 fold-change values capped at ±3 and −log10(adjusted P value) values capped at 10 for visualization.

#### Alternative splicing and exon-usage analysis

Alternative splicing analysis was designed following the general strategy used to identify SAFB-dependent alternative splicing events by Ilık et al. (2024)^18^, with modifications for the present datasets. Briefly, a standard two-pass STAR alignment strategy was used to analyze annotated and novel splice junctions. In the first pass, trimmed paired-end reads from all six RNA-seq samples were aligned to GRCh38 using STAR v2.7.11b. Novel splice junctions supported by at least three uniquely mapped reads with a minimum overhang of 10nt were retained and combined across samples. These junctions were supplied to a second STAR alignment to generate final coordinate-sorted BAM files and splice-junction tables.

ZNF638-dependent splicing events were identified using two complementary approaches. First, differential splice-junction usage was analyzed using DEXSeq^50^. STAR second-pass junction counts were assigned to GENCODE v49 genes, and junctions with fewer than 10 uniquely mapped reads across all six samples were excluded. DEXSeq was used to identify splice junctions whose relative usage within a gene differed between ΔZNF638 and wildtype cells. ΔZNF638 cells were compared with wildtype cells using two biological replicates per genotype. Junctions with P<0.05 and |log2 fold change|>1 were used for initial event identification, with adjusted P<0.05 and |log2 fold change|>1 providing a more stringent significance criterion.

Second, differential usage of annotated exons was analyzed independently using DEXSeq to identify exon-inclusion events that may have been missed by the splice-junction-based approach due to filtering criteria. GENCODE v49 exon annotations were converted into non-overlapping exon regions, and RNA-seq reads were counted across each region. DEXSeq was used to identify exons whose relative usage compared with other exons of the same gene differed between ΔZNF638 and wildtype cells. Exon regions with fewer than 10 total reads across all samples were excluded.

Events identified by the two approaches were combined and deduplicated to generate the final set of 72 high-confidence ZNF638-dependent exon-inclusion events. SAFB association was determined by direct genomic overlap with the published SAFB-family FLASH peak set from Ilık et al. (2024)^18^, identifying 31 SAFB-associated events.

For each event, RNA-seq coverage was quantified over the affected exon or novel exonized region and across the other annotated exons of the corresponding gene using CPM-normalized bigWig files. Relative exon usage was calculated as coverage over the event divided by the median coverage of the other annotated exons of the same gene. Coverage was averaged across biological replicates, and the change in relative exon usage was calculated between ΔZNF638 and wildtype cells. The same ZNF638-defined event coordinates were analyzed in ΔTASOR cells for comparison. Representative RNA-seq tracks were visualized using IGV.

#### Long-exon and H3K9me3 analysis

Unless otherwise indicated, analyses were performed using custom scripts. GENCODE v49 exon annotations were filtered to retain long exons (≥1kb), and exon coordinates were intersected with published SAFB-family FLASH peaks from Ilık *et al.* (2024; GEO GSE223263, FLASH series GSE223253). Exons directly overlapping a FLASH peak were classified as SAFB-bound. This identified 28,084 annotated long exons, of which 4,172 were SAFB-bound.

#### Relative exon usage

RNA-seq coverage was quantified for each of the 4,172 SAFB-bound long exons and across the other annotated exons of the corresponding gene using CPM-normalized bigWig files. Coverage was averaged across biological replicates. For each exon, ZNF638-dependent exon-usage change was calculated as the log2 fold change in target-exon coverage between ΔZNF638 and wildtype cells minus the corresponding log2 fold change in the median coverage of the other annotated exons of the same gene.

#### H3K9me3 and SAFB occupancy

H3K9me3 signal was quantified over the same 4,172 SAFB-bound long-exon coordinates from all-mapped, duplicate-removed, CPM-normalized ChIP–seq bigWig files and averaged across biological replicates. TASOR-dependent H3K9me3 was calculated as log2[(WT H3K9me3+0.01)/(ΔTASOR H3K9me3+0.01)]. Exons with TASOR-dependent H3K9me3 ≥1.5 and mean WT H3K9me3 ≥0.05 were classified as H3K9me3-positive, yielding 59 exons. SAFB occupancy was quantified from the published FLASH bigWig signal over the corresponding overlapping SAFB peak and compared between H3K9me3-positive and H3K9me3-negative exons. Genomic overlap between the 59 H3K9me3-positive exons and the 72 ZNF638-dependent exon-inclusion events was assessed from genomic coordinates.

### Statistics and reproducibility

Unless otherwise indicated, experiments were performed using independent biological replicates as defined for each experiment. For reporter assays, biological replicates represent independently generated cell populations produced by separate reporter integrations and selections. For sequencing experiments, biological replicates represent independently prepared cell populations and sequencing libraries. Exact numbers of biological replicates are indicated in the corresponding Methods sections and figure legends.

Statistical analyses of qPCR and other targeted experimental comparisons were performed using GraphPad Prism. Comparisons involving more than two groups were performed using ordinary one-way ANOVA unless otherwise indicated. Genome-wide differential gene-expression analyses were performed using DESeq2 with Benjamini–Hochberg-adjusted P-values, and differential exon or splice-junction usage was analyzed using DEXSeq. Correlations between continuous genomic variables were assessed using Spearman correlation. Statistical thresholds used for individual genome-wide analyses are described in the corresponding Methods sections and figure legends. Data visualization and additional computational analyses were performed using R and custom scripts. Error bars and the statistical tests used for individual experiments are defined in the corresponding figure legends.

### Data visualization and figure preparation

Unless otherwise indicated, statistical analyses and data visualization were performed using GraphPad Prism, R/RStudio or custom Python scripts. Figures were assembled and subjected to final graphical editing in Adobe Illustrator. Schematics and conceptual models were generated using BioRender and finalized in Adobe Illustrator.

### Use of generative artificial intelligence

Generative artificial intelligence tools were used extensively during the development and preparation of this study. ChatGPT (OpenAI), accessed through the Harvard University secure AI environment, and Claude (Anthropic), accessed through the Howard Hughes Medical Institute (HHMI) AI environment, were used to assist with development and troubleshooting of computational scripts, refinement of analysis workflows, organization and interpretation of computational outputs, and drafting, editing and restructuring of manuscript text. AI-assisted code and analyses were executed on the underlying experimental datasets and independently inspected and validated against source data and expected outputs before use. All experimental design decisions, interpretation of results, scientific conclusions and final manuscript content were determined and verified by the authors, who take full responsibility for the work.

## ACKNOWLEDGEMENTS

We thank Karen Adelman, Sun Hur, Richard Young, Harleen Saini and members of the Moazed lab for helpful discussions, Justin Becker for bioinformatics training, and Joanna Wysocka for providing the ORF2 construct. R.M. thanks Craig Mello, Takao Ishidate and Masaki Shirayama for training and mentorship.

## AUTHOR CONTRIBUTIONS

R.M. and D.M. conceived the study; R.M. designed and performed experiments, analyzed data, performed computational analyses, prepared the figures and wrote the manuscript. J.A.P. and S.P.G. performed mass-spectrometry analysis. D.M. supervised the study, and reviewed and edited the manuscript.

## DATA AND CODE AVAILABILITY

## Data availability

Raw and processed RNA-seq and ChIP-seq data generated in this study have been deposited in GEO under accession GSE348594 and GSE348593, respectively. The RAW mass spectrometry proteomics data have been deposited to the ProteomeXchange Consortium via the PRIDE^51^ partner repository with the dataset identifier PXD085125. Processed mass spectrometry data is supplied as supplementary tables accompanying this manuscript.

## Code availability

Custom code used for SAFB motif analysis, sequence-architecture scoring, genomic analyses and sequence modifications is available at [Moazed LabGitHub URL].

## SUPPLEMENTARY FIGURES

**Figure S1.**
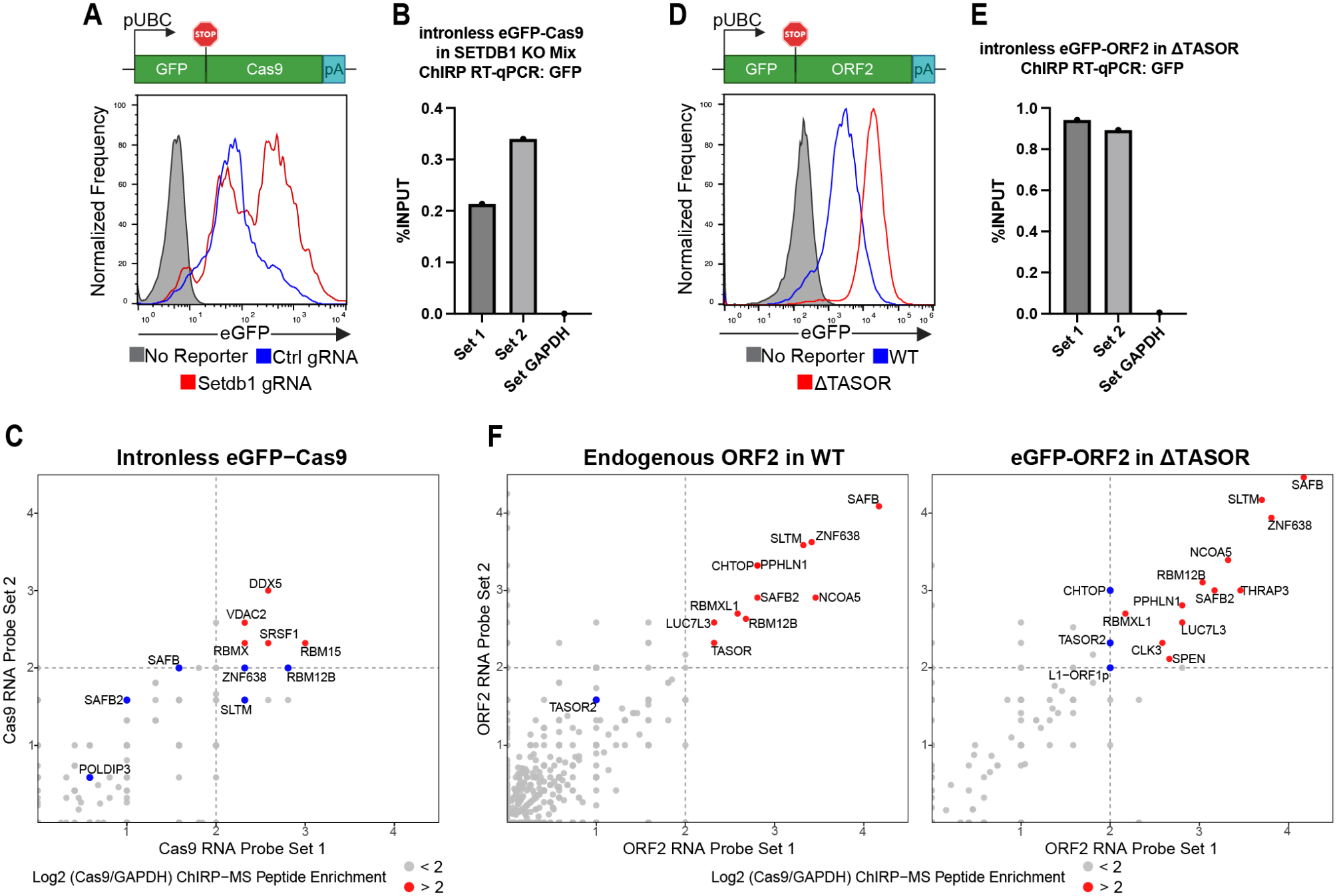
Identification of HUSH-target RNA-associated factors by ChIRP–MS. **(A)** Wildtype cells carrying a stably integrated piggyBac intronless eGFP–Cas9 reporter were subjected to pooled SETDB1 knockout, generating a mixed (non-clonal) population. FACS analysis shows reporter expression following SETDB1 knockout in this population and the GFP⁺ cells that were subsequently selected and expanded for ChIRP–MS. **(B)** ChIRP RT–qPCR analysis of eGFP–Cas9 RNA recovery using two independent probe sets targeting eGFP–Cas9. GAPDH mRNA probe set C was used as a control. **(C)** ChIRP–MS analysis of proteins associated with intronless eGFP–Cas9 RNA following SETDB1 knockout. Enrichment measured with probe set 1 is plotted on the x-axis and probe set 2 on the y-axis. Values are shown as log2 fold enrichment relative to peptide counts recovered by GAPDH mRNA ChIRP. Proteins successfully recovered with both probe sets are highlighted in red, proteins of interest are highlighted in blue. **(D)** FACS analysis of eGFP–ORF2 reporter expression in ΔTASOR cells. **(E)** ChIRP RT–qPCR analysis of eGFP–ORF2 RNA recovery using two independent ORF2 probe sets. GAPDH mRNA probe set C was used as a control. **(F)** ChIRP–MS analysis of ORF2 RNA-associated proteins. (left) ChIRP–MS targeting endogenous LINE-1 ORF2 RNA in wildtype cells. (right) ChIRP–MS targeting eGFP–ORF2 reporter RNA in ΔTASOR cells. Values are shown as log2 fold enrichment relative to peptide counts recovered by GAPDH mRNA ChIRP. Proteins successfully recovered with both probe sets are highlighted in red, proteins of interest are highlighted in blue. Note: (The probe set C GAPDH mRNA from ΔTASOR cells had unusually low peptide numbers. Therefore, normalization for the eGFP-ORF2 ChIRP peptide enrichment in ΔTASOR cells was done using the GAPDH mRNA ChIRP from the WT cells).

**Figure S2.**
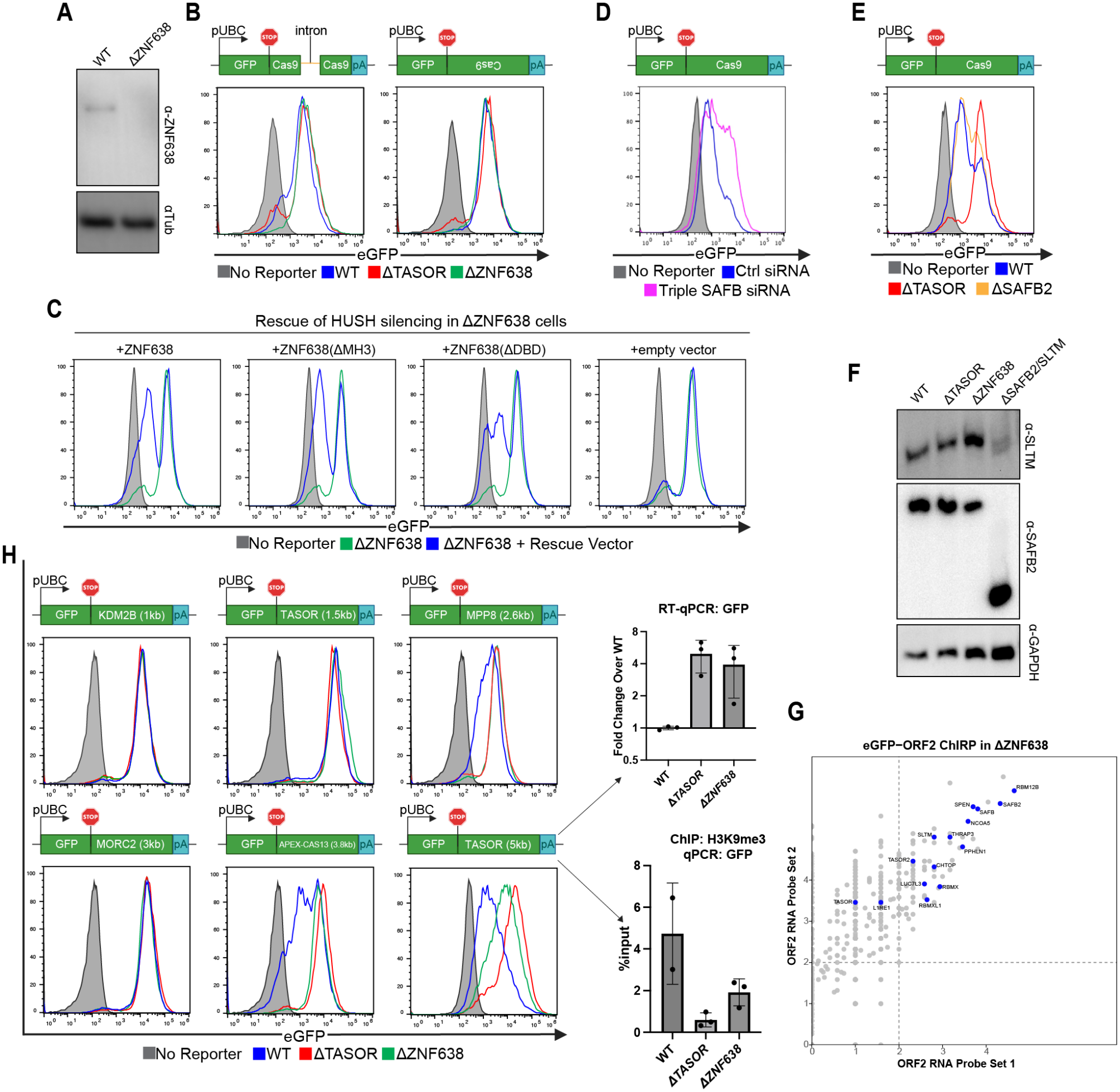
ZNF638 and SAFB proteins are required for HUSH-mediated silencing of intronless target RNAs. **(A)** Western blot analysis confirming loss of ZNF638 in clonal ΔZNF638 cells. **(B)** FACS analysis of intron-containing eGFP–Cas9 and reverse-complement eGFP–Cas9^rev^ reporters in wildtype, ΔTASOR, and ΔZNF638 cells. **(C)** FACS analysis of intronless eGFP–Cas9 reporter expression in ΔZNF638 cells rescued with full-length ZNF638 or mutants lacking the MH3 or DNA-binding domain (DBD). **(D)** FACS analysis of intronless eGFP–Cas9 reporter expression following simultaneous siRNA-mediated depletion of SAFB1, SAFB2, and SLTM or control siRNA. **(E)** FACS analysis of intronless eGFP–Cas9 reporter expression in wildtype, ΔTASOR, and ΔSAFB2 cells. **(F)** Western blot analysis confirming loss of SAFB2 and SLTM in ΔSAFB2/ΔSLTM cells. **(G)** ChIRP–MS analysis of proteins associated with eGFP–ORF2 RNA in ΔZNF638 cells using two independent ORF2 probe sets. Enrichment measured with probe set 1 is plotted on the x-axis and probe set 2 on the y-axis. Values are shown as log2 fold enrichment relative to peptide counts recovered by GAPDH mRNA ChIRP. Proteins of interest are highlighted in blue. **(H)** FACS analysis of six additional HUSH-target exon reporters in wildtype, ΔTASOR, and ΔZNF638 cells following de-novo reporter integration and selection. RT–qPCR and H3K9me3 ChIP–qPCR analyses of the reporter containing a 5-kb TASOR cDNA are shown alongside the corresponding FACS analysis. RNA levels were normalized to GAPDH mRNA and plotted as log2 fold change relative to wildtype; H3K9me3 enrichment is plotted as percent input. Each dot represents an independent biological replicate derived from an independent de novo reporter integration and selection. Data are presented as mean ± SD.

**Figure S3.**
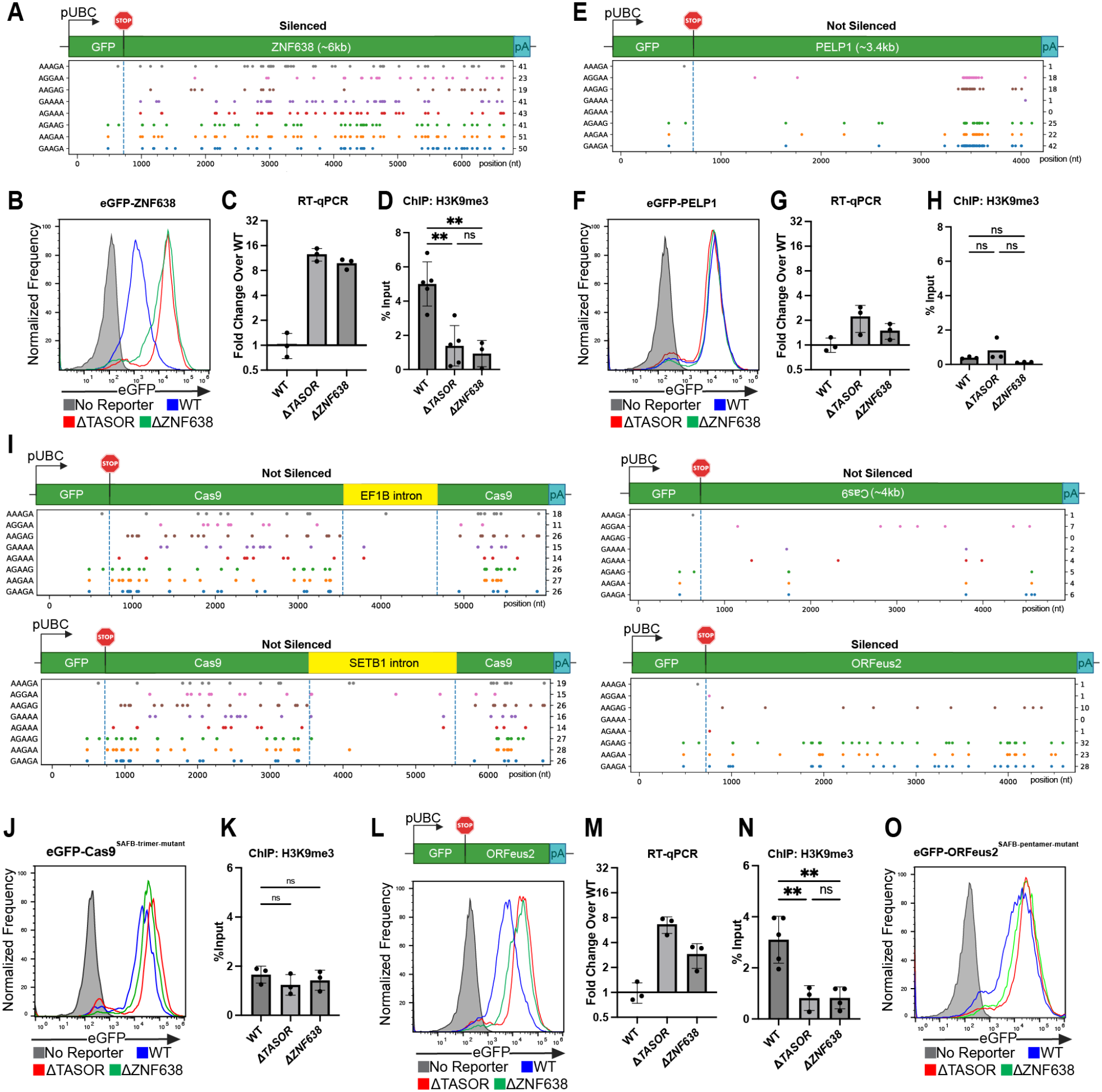
SAFB motif content and continuity are associated with HUSH susceptibility. **(A)** Distribution of SAFB-associated motifs across the eGFP–ZNF638 reporter sequence. The dashed line indicates the eGFP stop codon. **(B)** FACS analysis of eGFP–ZNF638 reporter expression in wildtype, ΔTASOR, and ΔZNF638 cells. **(C)** RT–qPCR analysis of eGFP–ZNF638 reporter RNA levels, normalized to GAPDH mRNA and plotted as log2 fold change relative to wildtype. **(D)** ChIP–qPCR analysis of H3K9me3 enrichment at the eGFP–ZNF638 reporter locus, plotted as percent input. **(E)** Distribution of SAFB-associated motifs across the eGFP–PELP1 reporter sequence. The dashed line indicates the eGFP stop codon. **(F)** FACS analysis of eGFP–PELP1 reporter expression in wildtype, ΔTASOR, and ΔZNF638 cells. **(G)** RT–qPCR analysis of eGFP–PELP1 reporter RNA levels, normalized to GAPDH mRNA and plotted as log2 fold change relative to wildtype. **(H)** ChIP–qPCR analysis of H3K9me3 enrichment at the eGFP–PELP1 reporter locus, plotted as percent input. **(I)** Schematics and SAFB motif distributions of engineered reporter sequences used to examine intron insertion, Cas9 reverse complementation, and ORFeus2 sequence remodeling. Dashed lines indicate the eGFP stop codon. **(J)** FACS analysis of the eGFP–Cas9^trimer-mutant^ reporter, in which all GAA, AGA, and AAG trimers were disrupted by G-to-C substitutions. **(K)** ChIP–qPCR analysis of H3K9me3 enrichment at the eGFP–Cas9 trimer-mutant reporter locus, plotted as percent input. **(L)** FACS analysis of eGFP–ORFeus2 reporter expression in wildtype, ΔTASOR, and ΔZNF638 cells. **(M)** RT–qPCR analysis of eGFP–ORFeus2 reporter RNA levels, normalized to GAPDH mRNA and plotted as log2 fold change relative to wildtype. **(N)** ChIP–qPCR analysis of H3K9me3 enrichment at the eGFP–ORFeus2 reporter locus, plotted as percent input. **(O)** FACS analysis of the SAFB pentamer-mutant eGFP–ORFeus2^G→C^ reporter in the indicated genotypes. For panels **(C), (D), (G), (H), (K), (M), and (N)**, each dot represents an independent biological replicate derived from an independent de novo reporter integration and selection. For H3K9me3 ChIP–qPCR panels **(D), (H), (K), and (N)**, statistical significance between genotypes was assessed by ordinary one-way ANOVA. Data are presented as mean ± SD.

**Figure S4.**
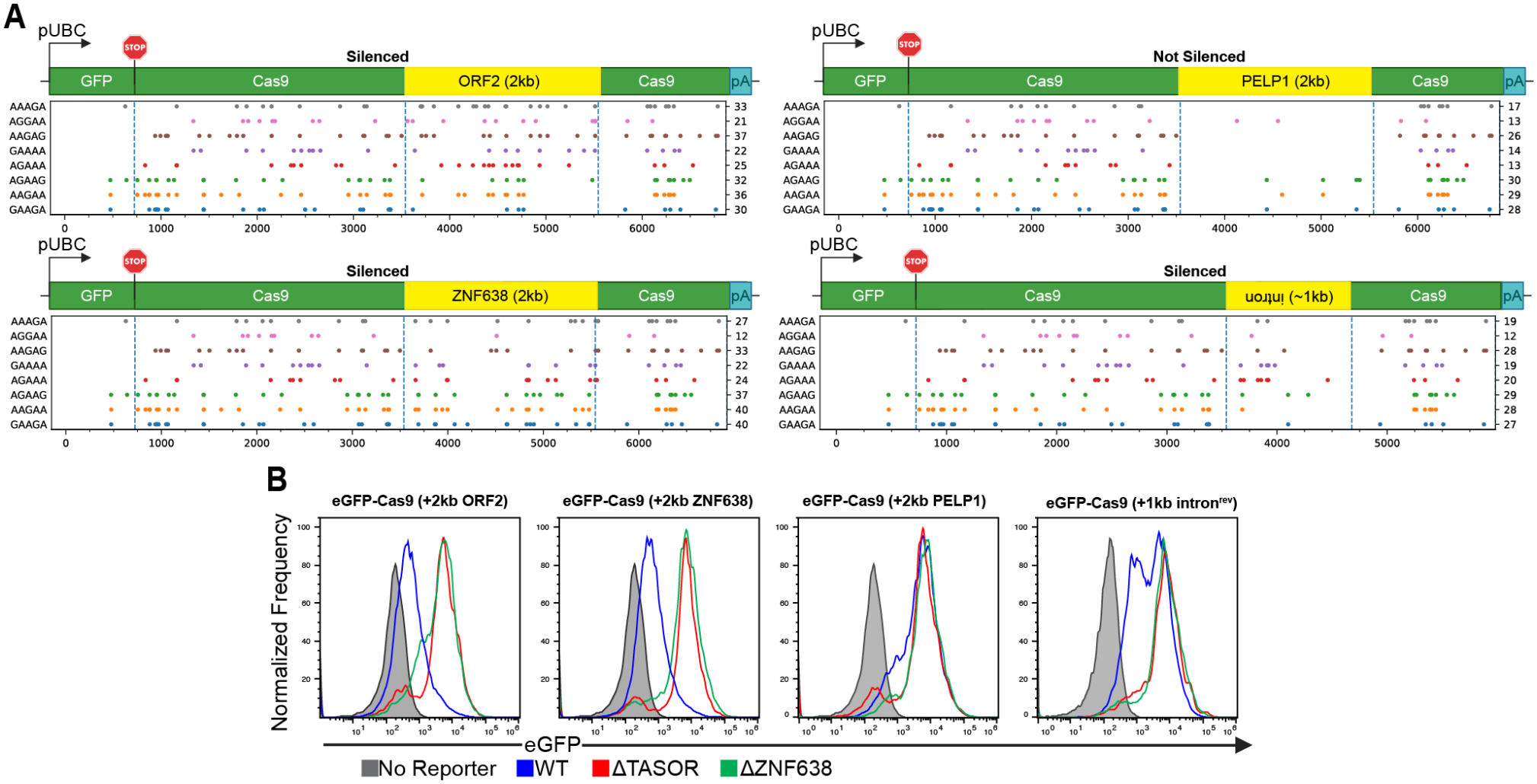
SAFB motif architecture influences HUSH susceptibility. **(A)** Schematics of SAFB motif distributions across engineered eGFP–Cas9 reporters containing insertions of exonic sequences derived from ORF2, ZNF638, or PELP1, or a reverse-complemented intronic sequence, illustrating changes in SAFB motif architecture. **(B)** FACS analysis of the indicated eGFP–Cas9 insertion reporters in wildtype, ΔTASOR, and ΔZNF638 cells.

**Figure S5.**
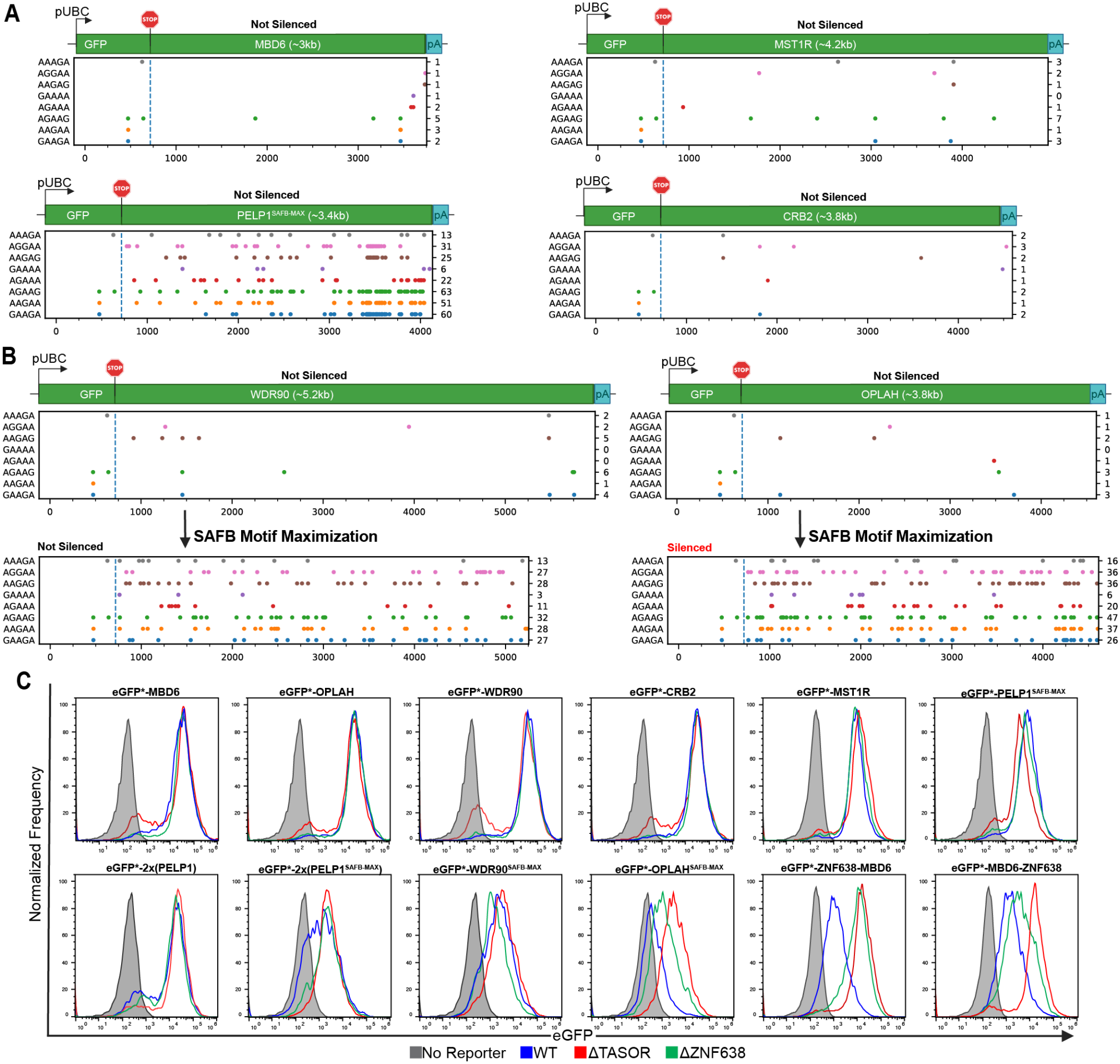
SAFB motif enrichment differentially alters HUSH susceptibility across RNA sequence contexts. **(A)** Distribution of SAFB-associated pentamer motifs across long HUSH-resistant reporter cDNA sequences and their SAFB motif-maximized derivatives. HUSH-resistant cDNAs were selected from long (>3.5 kb) transcripts with low SAFB motif content. Motif-maximized derivatives were generated by synonymous sequence modification while preserving the encoded amino acid sequence. **(B)** (top) Distribution of SAFB-associated pentamer motifs across the HUSH-resistant reporters containing motif-depleted WDR90 and OPLAH cDNAs. (bottom) Same distribution on the same reporters, after the cDNAs have undergone SAFB-pentamer-motif maximization while preserving amino acid sequence. **(C)** FACS analysis of the indicated HUSH-resistant reporters and engineered derivatives with altered SAFB motif content, length, or sequence organization in wildtype, ΔTASOR, and ΔZNF638 cells.

**Figure S6.**
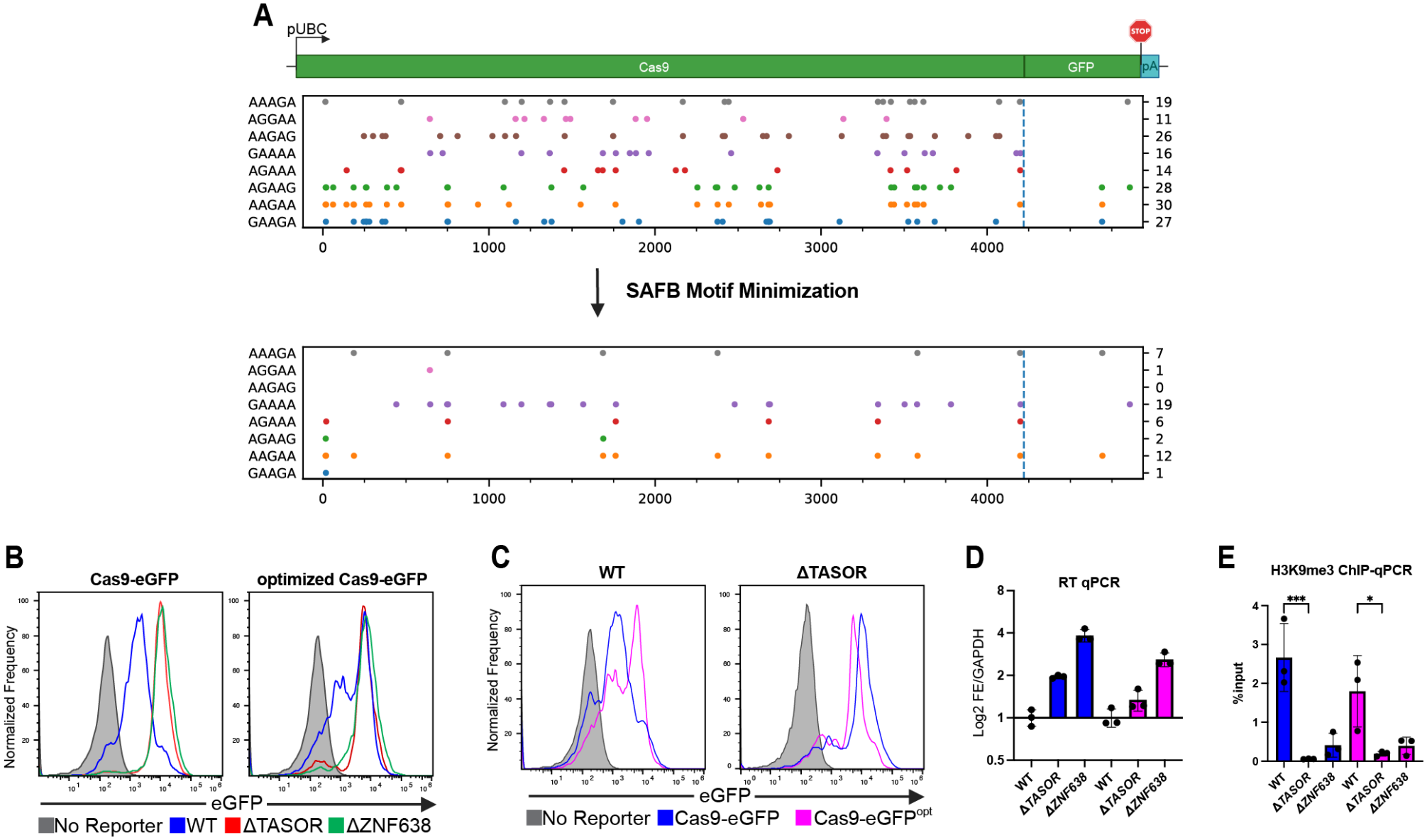
SAFB motif optimization enables rational engineering of transgene silencing. **(A)** Distribution of SAFB-associated pentamer motifs across long the Cas9-eGFP reporter before and after SAFB-motif-optimization. Both reporters encode the same amino-acid sequence. SAFB-motif-optimization was designed to disrupt the motifs and their continuous motif organization. **(B)** FACS analysis of the Cas9-eGFP before and after optimization in wildtype, ΔTASOR, and ΔZNF638 cells. **(C)** FACS analysis of side-by-side comparison of the Cas9-eGFP reporters (before vs after optimization) in wildtype or ΔTASOR cells to highlight HUSH-dependent effects on expression (left panel) versus HUSH-independent effects (right). **(D)** RT-qPCR analysis of the Cas9-eGFP before and after optimization in wildtype, ΔTASOR, and ΔZNF638 cells, normalized to GAPDH mRNA levels. **(E)** H3K9me3 ChIP-qPCR analysis of the Cas9-eGFP before and after optimization in wildtype, ΔTASOR, and ΔZNF638 cells. For **(D)** and **(E)** each dot represents an independent biological replicate derived from an independent de novo reporter integration and selection. For H3K9me3 ChIP–qPCR panels **(E)**, statistical significance between genotypes was assessed by ordinary one-way ANOVA. Data are presented as mean ± SD.

**Figure S7.**
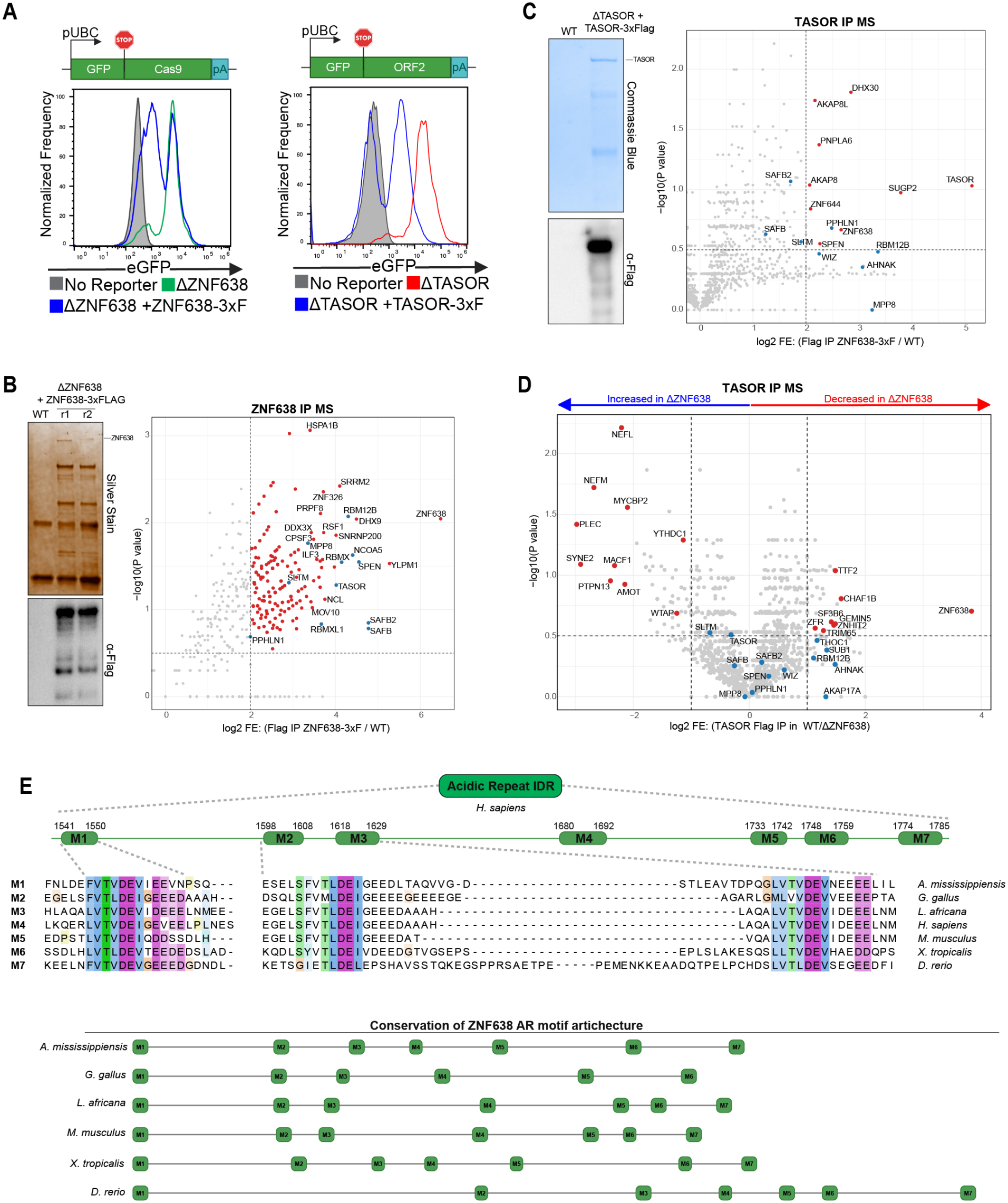
Biochemical and evolutionary characterization of ZNF638 interaction modules. **(A)** Silver-stained gel and western blot of ZNF638–3×FLAG affinity purification, together with IP–MS analysis of ZNF638-associated proteins. Peptide enrichment was normalized to the untagged control. **(B)** Coomassie-stained gel and immunoblot of TASOR–3×FLAG affinity purification, together with IP–MS analysis of TASOR-associated proteins. Peptide enrichment was normalized to the untagged control. **(C)** Functional rescue of ΔZNF638 and ΔTASOR cells with the corresponding 3×FLAG-tagged ZNF638 and TASOR transgenes used for IP–MS. Transgenes were stably integrated and maintained for several weeks before analysis. **(D)** TASOR IP–MS comparison between wildtype and ΔZNF638 cells. Peptide counts were normalized to TASOR abundance within each immunoprecipitation. Data are plotted as log2 fold change between wildtype and ΔZNF638, with proteins decreased in ΔZNF638 shown to the right and proteins increased to the left. The y-axis represents −log10(P value). Two independent biological replicates were analyzed for each genotype. **(E)** Evolutionary conservation of the ZNF638 acidic-repeat architecture. Motif organization of human ZNF638 (top) with sequence alignments of human motifs M1–M7 (left side) and representative cross-species alignments of individual motifs (M2 and M3, right side) were generated using Clustal Omega. The SAFB-interacting core is conserved, whereas intervening spacer/linker sequences are more divergent. Comparison across vertebrates shows conservation of the higher-order organization of seven related motifs separated by disordered linkers.

**Figure S8.**
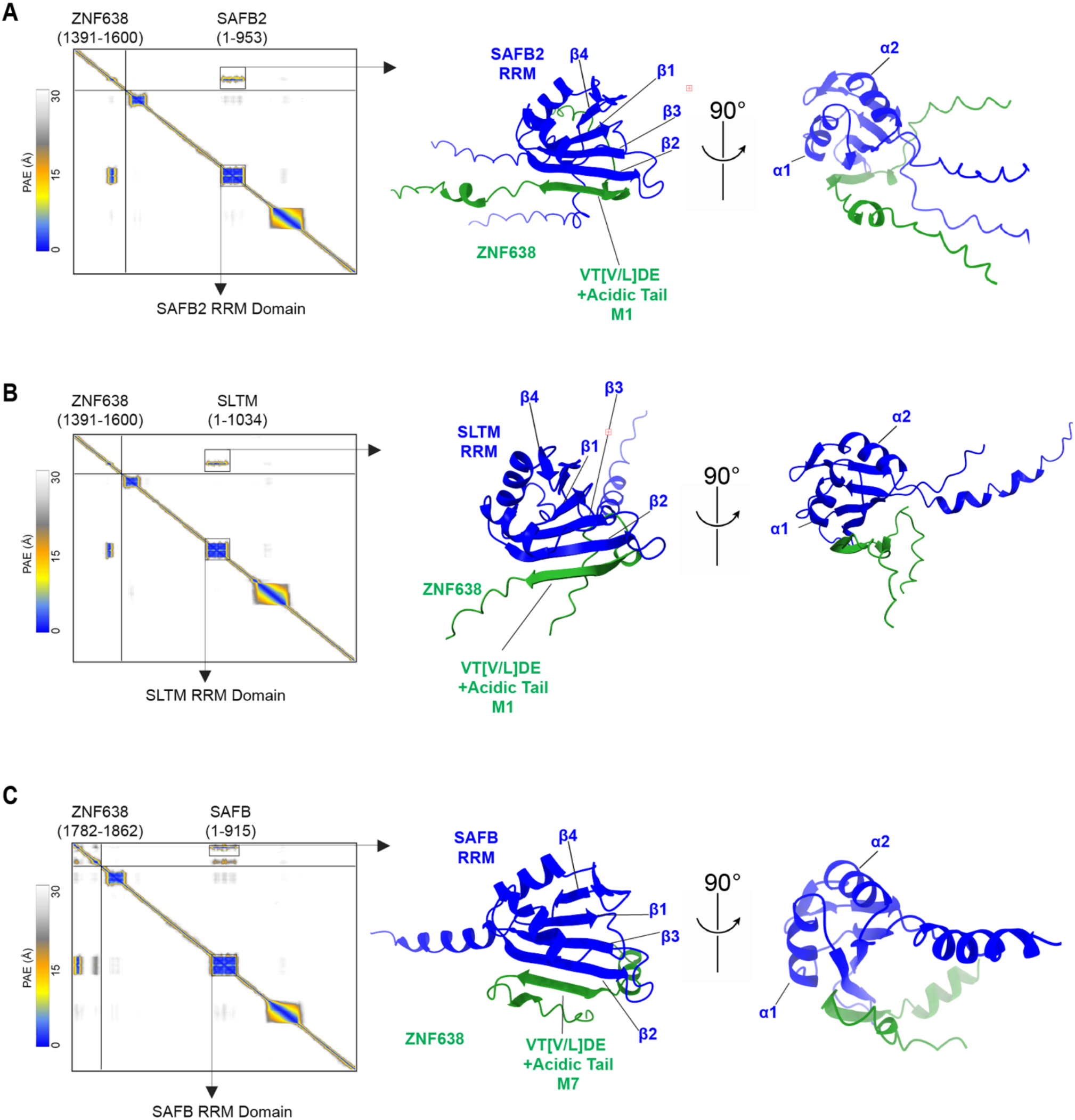
AlphaFold3-predicted interactions between ZNF638 and SAFB-family proteins. **(A, B)** AlphaFold3-predicted interactions between ZNF638 (residues 1397–1600) and the RNA recognition motifs (RRMs) of SAFB2 (A) and SLTM (B). **(C)** AlphaFold3-predicted interaction between a second ZNF638 acidic-repeat fragment (residues 1782–1862), containing the seventh SAFB-binding motif (M7), and the SAFB RRM. For each prediction, predicted aligned error (PAE) plots and structural models are shown, including orthogonal 90° rotations. Predicted protein–protein interaction interfaces are highlighted. The PAE color scale indicates predicted positional error in ångströms (Å), with lower values reflecting greater confidence in relative positioning.

**Figure S9.**
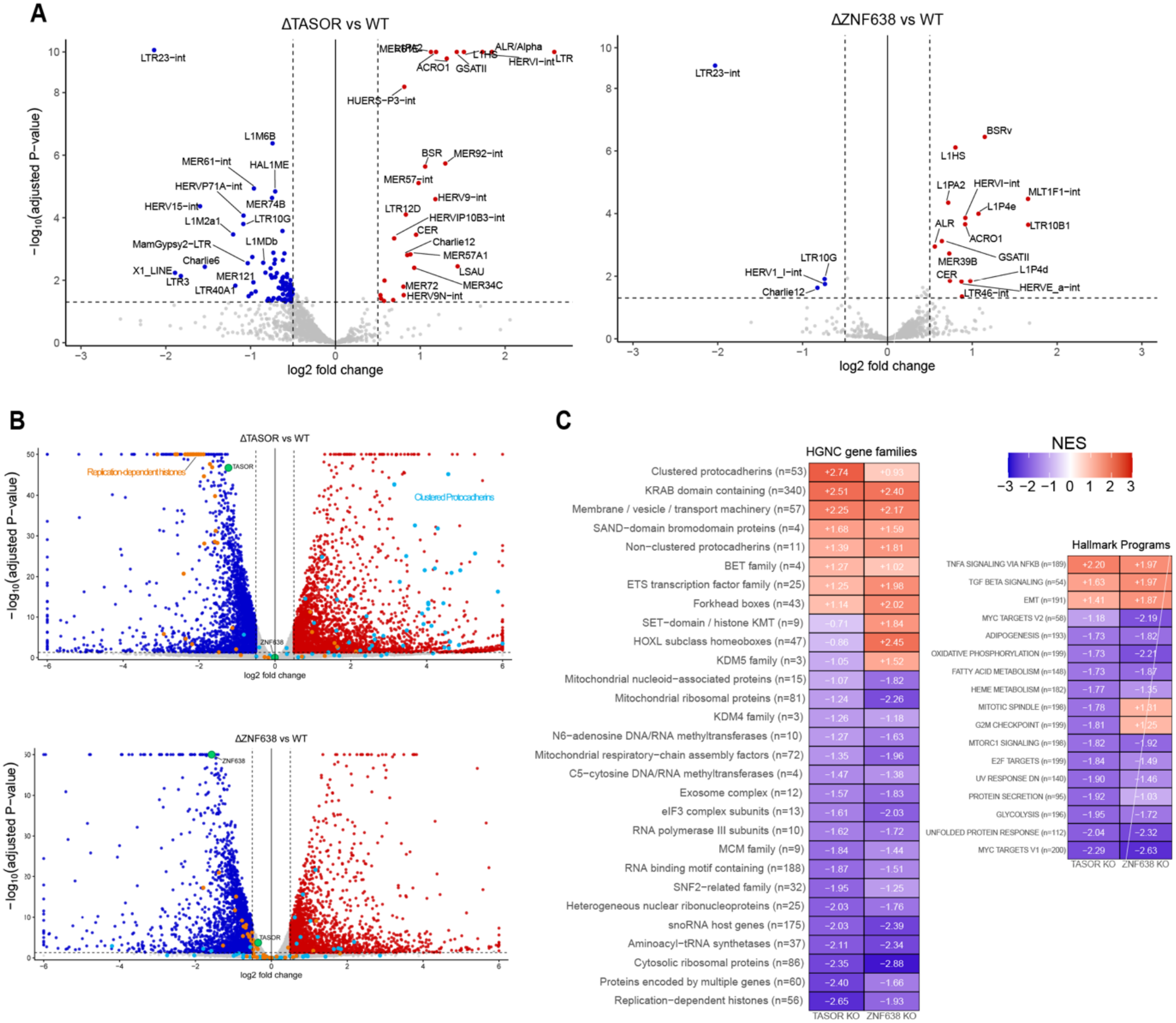
ZNF638 and TASOR regulate mainly overlapping but also distinct transcriptional programs. **(A)** Volcano plots showing differential expression analysis of repeat families in ΔTASOR and ΔZNF638 cells relative to wildtype following TEtranscripts analysis of RNA-seq data. Significantly upregulated repeat families are shown in red and significantly downregulated families in blue. **(B)** Volcano plots showing differential gene-expression analysis in ΔTASOR and ΔZNF638 cells relative to wildtype, highlighting clustered protocadherin (in teal) and replication-dependent histone genes (in orange). Significantly upregulated genes are shown in red and significantly downregulated genes in blue. **(C)** (left) HGNC gene-family enrichment analysis in ΔTASOR and ΔZNF638 cells. (right) Hallmark gene-set enrichment analysis in ΔTASOR and ΔZNF638 cells.

**Figure S10.**
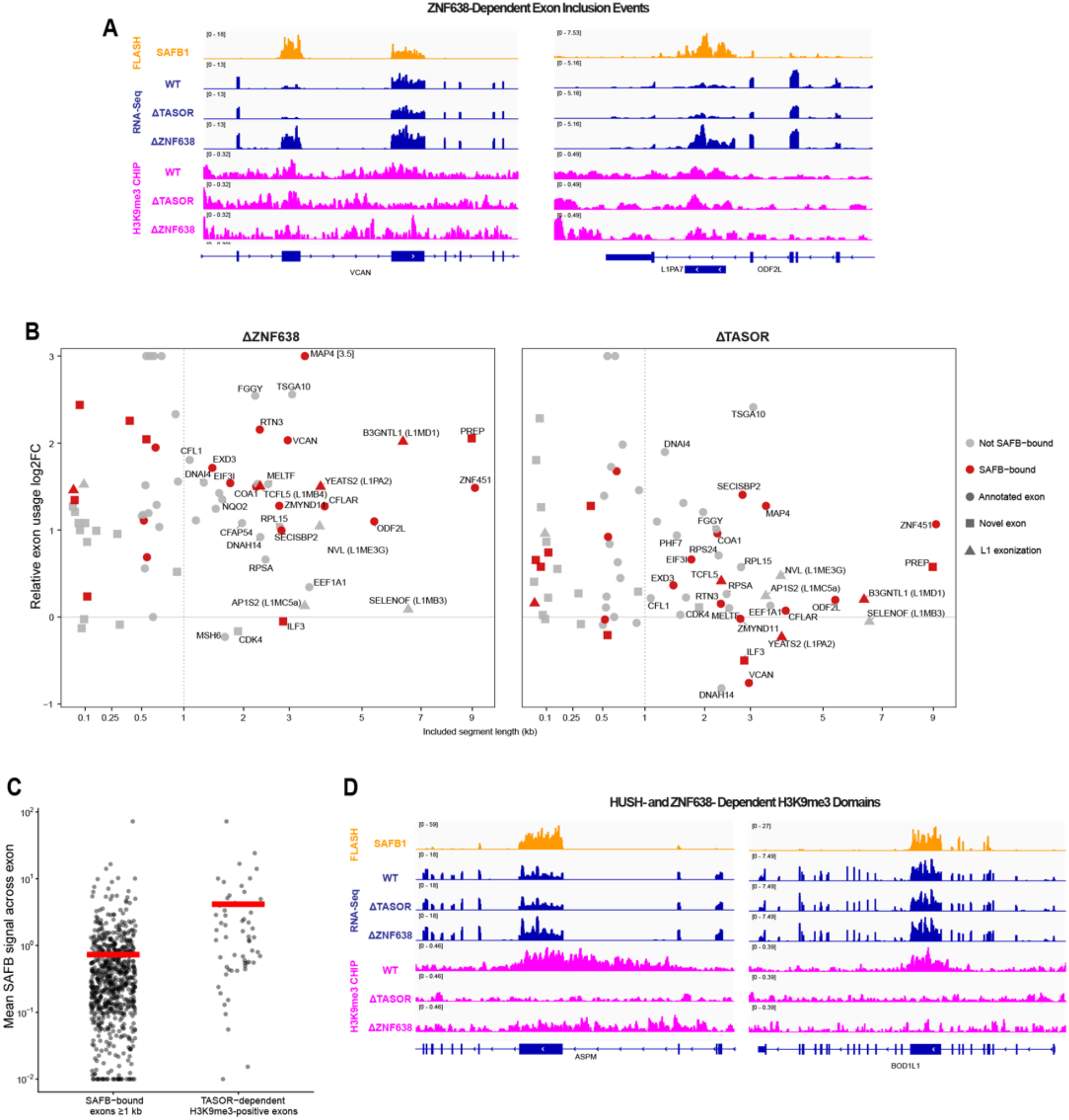
ZNF638 and SAFB proteins regulate long-exon and L1 inclusion independently of HUSH. **(A)** RNA-seq (blue) and SAFB1 FLASH (orange) IGV tracks at representative SAFB-bound regions within VCAN and ODF2L loci. SAFB1 FLASH data were obtained from Ilik *et al.* (2024)^18^. **(B)** Genome-wide analysis of ZNF638-dependent exon-inclusion events. Left, increased inclusion of annotated exons and novel exonization events in ΔZNF638 cells, with overlap with SAFB binding indicated. Right, the same events analyzed in ΔTASOR cells. Exon length (kb) is plotted on the x-axis and change in relative exon usage compared with other exons in the same transcript on the y-axis. **(C)** Analysis of SAFB-bound long exons comparing ZNF638-dependent exon usage and TASOR-dependent H3K9me3. Long exons with strong TASOR-dependent H3K9me3 are indicated. **(D)** Representative SAFB-associated long-exon loci (ASPM and BOD1L1) showing RNA-seq and H3K9me3 ChIP-seq signal in wildtype, ΔTASOR, and ΔZNF638 cells. RNA-seq tracks are shown in blue and H3K9me3 tracks in purple. The loci illustrate already-included long exons associated with broad TASOR- and ZNF638-dependent H3K9me3 domains.

**Figure S11.**
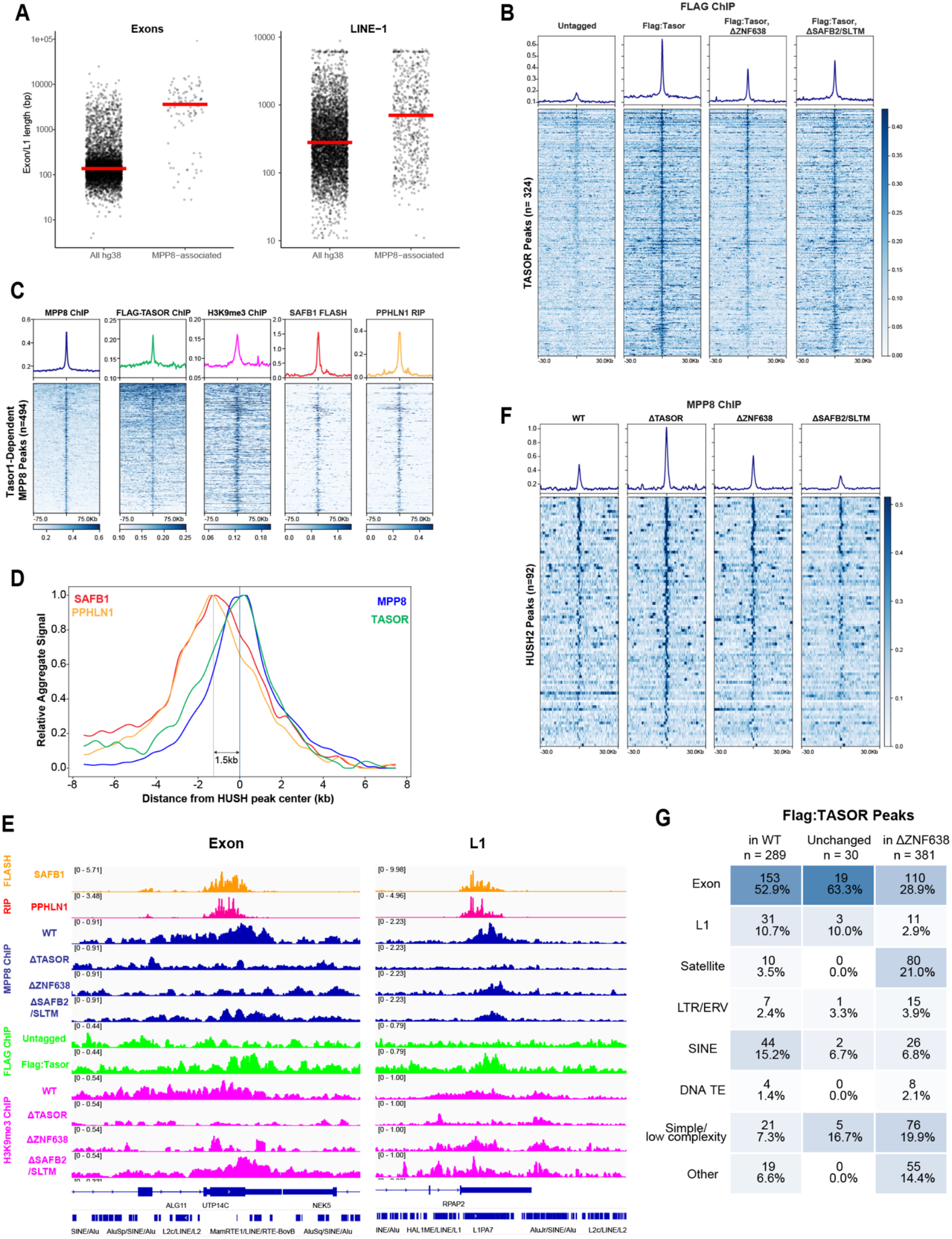
ZNF638 and SAFB proteins regulate HUSH occupancy and genomic distribution. **(A)** Size distributions of all annotated hg38 exons and hg38 LINE-1 elements compared with those overlapping TASOR-dependent MPP8 loci. Red lines indicate mean length. **(B)** FLAG–TASOR ChIP-seq heatmaps across endogenous HUSH loci in wildtype, ΔZNF638, and ΔSAFB2/ΔSLTM cells. FLAG–TASOR peaks were called against the untagged control and sorted by TASOR signal in ΔZNF638 cells to emphasize the continuum of ZNF638 dependence. **(C)** Genome-wide heatmaps showing published SAFB1 FLASH and PPHLN1 RIP-seq signal together with MPP8, FLAG–TASOR, and H3K9me3 ChIP-seq signal across endogenous HUSH loci, sorted by MPP8 signal at the peak. Published SAFB1 FLASH and PPHLN1 RIP-seq data were obtained from Ilik *et al.* (2024)^18^ and Seczynska *et al.* (2022)^11^, respectively. **(D)** Strand-oriented aggregate profiles of SAFB1 FLASH, PPHLN1 RIP, MPP8 ChIP, and FLAG–TASOR ChIP signal across endogenous HUSH loci. Loci are oriented in the direction of transcription. **(E)** Representative genome-browser tracks showing colocalization of SAFB1, PPHLN1, MPP8, FLAG–TASOR, and H3K9me3 at an exon within ALG11 (left) and an L1PA7 element overlapping the 3′ UTR of RPAP2 (right). **(F)** MPP8 ChIP-seq signal at published HUSH2 loci that overlap MPP8 peaks identified in ΔTASOR cells, shown in wildtype, ΔTASOR, ΔZNF638, and ΔSAFB2/ΔSLTM cells. **(G)** Genomic composition of FLAG–TASOR peaks in wildtype and ΔZNF638 cells, classified by overlap with exons, LINE-1 elements, and other repeat classes.

